# Multisensory integration in thalamoamygdala pathway for fear representation shared between self and others

**DOI:** 10.64898/2026.12.13.773727

**Authors:** Xuyan Guan, Dandan Geng, Qiongwei Li, Yaning Li, Yao Lu, Huan Wang, Huating Gu, Miao Zhao, Zhonghe Chen, Shuohao Sun, Jing Liang, Fan Zhang, Kexin Yuan, Yulong Li, Zhihui Liu, Jun Li, Peng Cao

## Abstract

Witnessing others’ trauma evokes a similar traumatic experience in an observer. How does the brain feed the sensory signals of observed threats into the fear-processing center to produce a shared traumatic experience? Using a “horror play” paradigm to induce observational fear in mice, we found that *Adcyap1*-expressing neurons in the medial sector of the auditory thalamus (ATm) are required for both observational and self-experienced fear. By integrating auditory, visual, and nociceptive inputs from multiple brainstem regions, these neurons encode both observed and self-experienced threats. They relay shared threat representations to the lateral amygdala (LA), where they release *Adcyap1*-encoded PACAP to promote observational fear memory. Under chronic stress, the *Adcyap1*+ ATm–LA circuit becomes maladaptive, with elevated *Adcyap1* expression driving excessive PACAP signaling and fear overgeneralization. These findings suggest that observed and self-experienced threat signals converge on the same node before feeding into the amygdala, thereby generating fear representation shared between self and others.

## INTRODUCTION

By observing others, humans can vicariously experience others’ affective states, a core component of empathy (**Decety and Jackson, 2004**; **Singer and Lamm, 2009**; **Zaki and Ochsner, 2012**; **de Waal and Preston, 2017**). Observational fear (OBF), an empathy-associated behavior conserved across humans and animals, offers an experimentally tractable model for probing neural representations of affective states shared between self and others (**Debiec and Olsson, 2017**; **Kim et al., 2019**). In susceptible individuals, witnessing others’ trauma may elevate the risk of stress-related psychiatric disorders, such as post-traumatic stress disorder (PTSD) (**Wesarg-Menzel et al., 2025**). Thus, elucidating the neural basis of OBF is critical for understanding both normal social cognition and the circuit dysfunction underlying psychiatric disorders.

In recent decades, the neural basis of OBF has been intensively studied in rodents (**Keum and Shin, 2019**; **Keysers and Gazzola, 2023**), leading to two major insights. <u>First</u>, prior studies have systematically mapped key brain regions mediating OBF and fear memory, which collectively constitute a distributed corticolimbic network. As a central node within this network, the anterior cingulate cortex (ACC) contributes to emotional contagion and the representation of socially derived affective states (**Jeon et al., 2010**; **Carrillo et al., 2019**; **Choi et al., 2025**). The ACC interacts with the basolateral amygdala to link socially observed experiences to fear learning and memory formation (**Allsop et al., 2018**). Dorsomedial and ventromedial prefrontal cortical (dmPFC and vmPFC) circuits exert top-down regulation over social affective processing (**Huang et al., 2023**; **Silverstein et al., 2024**). The hippocampus supports contextual encoding and memory formation during OBF (**Terranova et al., 2022**; **Peng et al., 2024**). <u>Second</u>, neurons responsive to both OBF and self-experienced fear (SEF) have been identified across multiple corticolimbic regions. Initially characterized in the ACC via electrophysiological recording and termed emotional “mirror neurons”, these cells encode the pain of others through a neural code shared with first-hand pain experience (**Carrillo et al., 2019**). Subsequent calcium imaging studies of GCaMP-labeled neuronal populations have uncovered analogous cells in the ACC and dmPFC, with variable neuronal proportions across regions (**Silverstein et al., 2024**; **Choi et al., 2025**). These findings suggest that convergent coding of OBF and SEF may serve as a neural substrate for observational fear.

Despite substantial progress in delineating the corticolimbic mechanisms underlying OBF, how the sensory signals of observed threats are integrated into the fear-processing center to produce a shared traumatic representation remains unclear. We hypothesized that the ascending sensory pathways harbor multisensory neuronal populations that integrate sensory cues associated with both OBF and SEF (**Morrison et al., 2004**), thereby providing downstream corticolimbic circuits with convergent threat representations to support mirror-like coding.

In this study, using a “horror play” paradigm to elicit OBF in mice, we demonstrate that *Adcyap1+* neurons in the medial sector of the auditory thalamus (ATm), a brain region containing the posterior intralaminar thalamic nuclei (PIN), peripeduncular nucleus (PP), medial division of the medial geniculate body (MGBm), and suprageniculate nucleus, are required for both OBF and SEF. By integrating auditory, visual, and nociceptive inputs originating from multiple brainstem regions, these neurons encode both observed and self-experienced threats. Thereafter, they relay these shared threat representations to the lateral amygdala (LA), where they release pituitary adenylate cyclase-activating polypeptide (PACAP) encoded by *Adcyap1* to promote OBF memory. Under pathological conditions triggered by chronic stress, the *Adcyap1*+ ATm–LA circuit becomes maladaptive; elevated *Adcyap1* expression drives excessive PACAP signaling and generalization of fear memory. Collectively, these findings suggest that observed and self-experienced threat signals converge at the common entry point prior to feeding into the amygdaloid network, thereby producing a shared fear representation.

## MATERIALS AND METHODS

### Animals

All animal procedures were approved by the Administrative Panel on Laboratory Animal Care at the National Institute of Biological Sciences (NIBS), Beijing, China (NIBS2022M0028), and were performed in accordance with the approved protocols. C57BL/6J mice were used. The various mouse lines, including *Adcyap1*-2A-Cre, *Cck*-IRES-Cre, and *Slc17a7*-IRES-Cre, were imported from the Jackson Laboratory (JAX Mice and Services). *Adcyap1*^f/f^ mice were imported from GemPharmatech (https://www.gempharmatech.com/). Mice were maintained under a 12-h light/12-h dark cycle with *ad libitum* access to food and water. Three days prior to viral injection, mice were housed in groups of 3–5 per cage. After injection, each mouse was housed in a single cage for at least 3 weeks before subsequent experiments. To avoid potential sex-specific differences, we used male mice only.

### Viral vectors and stereotaxic injections

Adeno-associated viral (AAV) vectors of the AAV2/1, AAV2/8, AAV2/9 and AAV2-retro serotypes were used. All AAV and rabies virus (RV) vectors are listed in the Supplementary Table 3. Viral particles were purchased from OBiO Technology, Shanghai TaiTool Bioscience Inc. and BrainVTA Inc. The AAV titers before dilution were in the range of 0.8–1.5 × 10^13^ viral particles/mL. AAV vectors were diluted to a final titer of 5 × 10^12^ viral particles/mL for stereotaxic injection. The titer of RV was 5 × 10^8^ viral particles/mL.

Stereotaxic viral injections into the brain were performed according to our previously published work **(Xie et al., 2022)**. Mice were anesthetized by intraperitoneal administration of 1.25% tribromoethanol at 125–250 mg/kg. After the skull was leveled, standard surgical procedures were used to expose the injection sites above the ACC, ATm, MGB, LA, SC, IC, LPB, and VMH. Stereotaxic coordinates for injection were as follows: ACC: bregma +1.10 mm, lateral ±0.30 mm, and dura −1.60 mm; ATm: bregma −3.20 mm, lateral ±1.75 mm, and dura −3.60 mm; MGB: bregma −3.20 mm, lateral ±1.95 mm, and dura −2.75 mm; LA: bregma −1.82 mm, lateral ±3.45 mm, and dura −4.00 mm; Op of the SC: bregma −3.80 mm, lateral ±0.85 mm, and dura −1.35 mm; In of the SC: bregma −3.80 mm, lateral ±0.85 mm, and dura −2.00 mm; IC: bregma −4.96 mm, lateral ±1.20 mm, and dura −1.70 mm; LPB: bregma −5.02 mm, lateral ±1.35 mm, and dura −3.35 mm; VMH: bregma −1.46 mm, lateral ±0.50 mm, and dura −5.50 mm. Viral vectors were stereotaxically injected at 150 nL/min through a glass pipette connected to a Nanoliter Injector 201 (World Precision Instruments, Inc.) to minimize local tissue damage. After injection, the micropipette was left in place for at least 20 min before gradual withdrawal. The incision was then closed with sutures, and antibiotic ointment was applied to the surgical site.

For TeNT-mediated synaptic inactivation and chemogenetic inactivation, injections were bilateral. For anterograde and retrograde tracing, injections were unilateral. For optogenetic activation, injections were unilateral. For fiber photometry and Ca^2+^ imaging, injections were unilateral. Behavioral tests were conducted 3 weeks after viral injection. Slice physiology and histology were conducted at least 3 weeks after AAV injection.

### Cannula implantation and drug infusion

Cannula implantation and drug infusion followed the protocols outlined in our earlier research **(Xie et al., 2022).** Two cannulae were bilaterally implanted above the LA (bregma −1.82 mm, lateral ±3.45 mm, dura −4.00 mm). The inner and outer diameters of the cannula were 150 μm and 300 μm, respectively. The cannula was fixed to the skull using dental cement. Chemogenetic experiments were conducted at least 3 weeks after cannula implantation, while pharmacological infusion experiments were conducted at least 1 week after cannula implantation. For chemogenetic experiments, the cannula was connected to a catheter filled with clozapine-N-oxide (CNO) (1 mM, 500 nL) for injection. The other end of the catheter was connected to a Hamilton syringe (Hamilton, Reno, NV, USA) controlled by an infusion pump to drive CNO (50 nL/min). Behavioral testing began 30 min post-infusion. At the end of each experiment, all mice were perfused and coronal brain sections containing LA were inspected for the presence of a cannula track. Mice with no cannula track above the LA were excluded from further analysis.

### Optical fiber implantation

Optical fiber implantation followed the protocols outlined in our published work **(Xie et al., 2022)**. At 30 min after AAV injection, a ceramic ferrule with an optical fiber (200-µm diameter, NA 0.37) was implanted above the ATm (bregma −3.20 mm, lateral ±1.75 mm, dura −3.60 mm), optic nerve layer of the SC (bregma −3.80 mm, lateral ±0.85 mm, dura −1.35 mm), intermediate layer of the SC (bregma −3.80 mm, lateral ±0.85 mm, dura −2.00 mm), IC (bregma −4.96 mm, lateral ±1.20 mm, and dura −1.70 mm), LA (bregma −1.82 mm, lateral ±3.45 mm, dura −4.00 mm), VMH (bregma −1.46 mm, lateral ±0.50 mm, dura −5.50 mm), and LPB (bregma −5.02 mm, lateral ±1.35 mm, dura −3.35 mm). Ferrules were secured to the skull surface with dental cement. After implantation, the skin was sutured, and antibiotics were applied to the wound. Optogenetic and fiber photometry experiments were conducted at least 3 weeks after implantation.

### Fiber photometry

#### AAV injection and optical fiber implantation

To monitor calcium activity in *Adcyap1*+ neurons of the ATm, AAV-DIO-GCaMP7 was stereotaxically injected into the ATm of *Adcyap1*-2A-Cre mice, and an optical fiber (200 µm in diameter, NA 0.37) was implanted above the injection site. Similarly, for recordings of *Slc17a7*+ neurons in the LA, AAV-DIO-GCaMP7 was injected into the LA of *Slc17a7*-IRES-Cre mice, followed by optical fiber implantation above the LA. To record calcium activity in ATm-projecting neurons, AAV2-retro-Cre was injected into the ATm of wild-type mice, whereas AAV-DIO-GCaMP7 was delivered to candidate upstream regions, including the Op and In of the SC, IC, and LPB. Optical fibers were positioned above the corresponding injection sites. After optical fiber implantation, the skin was sutured, and antibiotics were applied to the surgical wound.

#### Fiber photometry system

GCaMP fluorescence signals were recorded using a commercial fiber photometry system (ThinkerTech, Nanjing, China) **(Gunaydin et al., 2014)**. Excitation light from a 488-nm laser was reflected by a dichroic mirror and focused through a 10× objective lens (NA = 0.3) into an optical commutator. The excitation light was delivered to the implanted optical fiber through a 2-m optical patch cable (core diameter: 230 μm; NA = 0.37). Laser power at the fiber tip was maintained at 20 μW to minimize photobleaching. Emitted GCaMP fluorescence **(Dana et al., 2019)** was filtered using a bandpass filter (MF525-39, Thorlabs) and detected by a photomultiplier tube (R3896, Hamamatsu). The signal was converted to voltage using an amplifier (C7319, Hamamatsu), filtered with a low-pass filter (40 Hz cut-off; Brownlee 440). Analogue voltage signals were digitized at 100 Hz and recorded using a Power1401 data acquisition system and Spike2 software (CED, Cambridge, UK).

#### Fiber photometry recording of Ca^2+^ signal

Fiber photometry recordings were conducted 3 weeks after viral injection. Calcium activity of *Adcyap1+* ATm neurons was recorded during exposure to four types of stimuli: synchronized audiovisual, visual-only, auditory-only presentation of the “horror movie”, and direct foot-shock stimulation. Calcium activity of ATm-projecting neurons in the SC, IC, and LPB was recorded in response to different sensory modalities: auditory-only and visual-only presentations of the “horror movie”, as well as direct foot-shock stimulation as noxious somatosensory stimuli. Calcium activity of *Slc17a7+* LA neurons was recorded during audiovisual presentation of the “horror movie”. Viral expression and optical fiber placement were verified histologically after completion of all recordings.

#### Fiber photometry recording of PACAP1.0 during behavioral testing

To monitor PACAP release in the LA, AAV-hSyn-PACAP1.0 was stereotaxically injected into the LA of wild-type mice, and an optical fiber (200 µm in diameter, NA 0.37) was implanted above the injection site. Fiber photometry recordings were performed 4 weeks after viral injection. For CRS mice, restraint was applied for 4 h daily for 14 consecutive days at a fixed daily time to minimize circadian variation. After each session, mice were returned to their home cages with *ad libitum* access to food and water. Control mice were left undisturbed in their home cages for 14 days. For GRAB-PACAP signal recording, mice were exposed to the audiovisual stimulation of the “horror movie”, and fluorescence signals were recorded before and during stimulus presentation. After the experiments, the optical fiber tip sites above the LA were histologically examined in each mouse.

### GRIN lens implantation and miniscope Ca^2+^ imaging

#### AAV injection and GRIN lens implantation

To monitor the activities of *Adcyap1+* ATm neurons before and during stimulation, microendoscopic imaging was performed as described previously **(Zhao et al., 2025)**. AAV-DIO-GCaMP7 was stereotaxically injected into the ATm of *Adcyap1*-2A-Cre mice. Two weeks later, mice underwent a second surgery for implantation of a GRIN lens (0.5-mm diameter, 6.1-mm length; Inscopix) above the ATm. After exposure of the brain surface, the GRIN lens was advanced toward the target region at 100 μm/min using a dedicated lens holder (Inscopix). To avoid damaging the superior sagittal sinus, the brain tissue above the ATm was not aspirated. To better ascertain the correct depth of the GRIN lens, the lens was connected to the miniscope imaging system to monitor the GCaMP fluorescence. The GCaMP fluorescence gradually increased and reached the optimal intensity, indicating the appropriate lens depth. Then the lens was anchored to the skull with dental cement. The silicone adhesive (Kwik-Sil, WPI) was used to cap the lens to avoid damage.

#### Baseplate attachment

Two weeks after GRIN lens implantation, a miniature microscope (nVista, Inscopix) and a baseplate (1050-002192, Inscopix) were attached to the top of the lens. The height of the microscope relative to the lens was adjusted until an in-focus imaging field was obtained. The baseplate was then secured with dental cement and fitted with a protective cover (1050-002193, Inscopix). Mice were housed individually during postoperative recovery and habituated to the miniscope apparatus for 30 min per day on three consecutive days before imaging.

#### Ca^2+^ imaging acquisition

Microendoscopic Ca^2+^ imaging was performed using a miniature fluorescence microscope (nVista, Inscopix) connected to a data acquisition system. Before the imaging sessions, the miniscope was mounted onto the baseplate and secured with locking screws. Behavior was recorded simultaneously using a lateral-view camera. A data acquisition device with Inscopix Data Acquisition Software (ver. 1.3.1) was used to establish a connection between the microscope, host computer, and camera. Synchronization between mouse behavior and Ca^2+^ imaging was implemented by using the external transistor-transistor logic (TTL) signals from the data acquisition device. Images were acquired at a resolution of 1 440 × 1 080 pixels with 473 nm excitation light at a fluorescence power of 0.375–1.0 mW/mm^2^, a frame rate of 20 Hz, and a pixel size of ∼0.625 μm/pixel.

#### Ca^2+^ imaging during OBF and SEF paradigm

On the day of the behavioral test, the test mouse was equipped with a miniscope and head-fixed above a treadmill, allowing free locomotion during behavioral recording. The test mouse was subsequently exposed to three types of stimuli derived from the “horror movie”: audiovisual, visual-only (silent video), and auditory-only (without visual information) presentations. After that, the test mouse was placed in the arena and subjected to footshock (1 mA, 1 s). To minimize photobleaching, the recording period was 10 min for each session. The GCaMP signals of single neurons were measured by normalizing GCaMP fluorescence (ΔF/F_0_).

#### Imaging data processing and analysis

Miniscope imaging data were processed using Inscopix Data Processing Software (v1.6.0) and custom MATLAB scripts (MathWorks). Raw imaging videos were spatially downsampled with a binning factor of 2 and subjected to motion correction. Neuronal spatial footprints and calcium signal traces were extracted using extended constrained non-negative matrix factorization for microendoscopic data (CNMF-E) in MATLAB. All extracted traces were denoised and deconvolved using the integrated CNMF-E algorithm. Each extracted cell was manually inspected based on the following criteria: circular spatial footprints, characteristic calcium transients with sharp rises and slow decays, and sufficient signal-to-noise ratio. Cells were excluded from further analysis if they exhibited abnormal spatial morphology, were located near the edge of the imaging field, showed low signal quality, or exhibited substantial overlap with neighboring cells (>60% spatial overlap and Pearson’s correlation coefficient >0.6 between calcium traces across the entire recording session). Calcium fluorescence signals were expressed as ΔF/F_0_ = (F(t) – F_0_)/F_0_, where F(t) represents the fluorescence intensity at time t and F₀ represents the mean fluorescence intensity during the baseline period (−5 to 0 s or −3 to 0 s). Neurons with peak ΔF/F_0_ values exceeding 5% during stimulus presentation were classified as stimulus-responsive. All traces from the same experimental condition were aligned and sorted based on the average Ca^2+^ fluorescence intensity difference of all the neurons. The mean activity trace was calculated by averaging across the traces of all neurons, with at least three trials for each stimulus type.

### Sensory stimuli

#### Visual, auditory, and nociceptive stimuli

To isolate the sensory components that contribute to fear-related responses, demonstrator mice were filmed during foot-shock exposure in a conditioning chamber. Recordings captured locomotor and defensive behaviors throughout stimulation and were subsequently presented to observer mice in place of direct interaction with demonstrators. Three presentation conditions were used: synchronized audiovisual stimulation, visual-only stimulation using silent video, and auditory-only stimulation without visual information. Direct foot-shock exposure was included to compare externally derived sensory cues with self-experienced nociceptive input. Behavioral and neuronal responses were then compared across audiovisual, visual, auditory, and nociceptive conditions.

#### Spectrum analysis of footshock-evoked mouse squeaks

To characterize the frequency features of demonstrator mouse squeaks, audio recordings obtained during foot-shock exposure were imported into Audacity for spectral analysis to generate frequency-amplitude spectra. Frequency was expressed in Hz and spectral amplitude in dB, enabling assessment of the spectral energy distribution and major frequency components of the squeaks.

#### Pure-tone stimulation

Pure tones at 1, 2, 4, 8, 16, 32, and 64 kHz were generated using Audacity software. Each tone was presented at 75 dB sound pressure level (SPL) for 5 s per trial to evaluate behavioral and neuronal responses across auditory frequencies.

### Chemogenetic and optogenetic manipulations

#### Chemogenetic inactivation of LPB neurons

For chemogenetic inactivation of LPB neurons, AAV-hSyn-hM4Di-EGFP or the control vector AAV-hSyn-EGFP was injected bilaterally into the LPB of the wild-type mice. Behavioral experiments were performed 3 weeks after viral injection. A CNO stock solution was prepared in saline at a concentration of 5 mg/mL. The working solution was prepared by diluting the CNO stock solution (1:10) with saline (0.5 mg/mL). Mice expressing hM4Di-EGFP or EGFP (control) in LPB neurons were intraperitoneally treated with CNO (1 mg/kg) and returned to their home cages for 30 min before testing. Mice were first tested in the “horror play” paradigm to evaluate OBF. One week later, mice were administered CNO 30 min prior to the SEF paradigm, and fear responses were subsequently evaluated. The behavior of each mouse was recorded with cameras. Fear-related responses were quantified using automated software or scored manually by an experimenter blinded to the experimental conditions.

#### Chemogenetic inactivation of the ATm–LA pathway

For chemogenetic inactivation of the ATm–LA circuit, AAV-DIO-hM4Di-mCherry or the control vector AAV-DIO-mCherry was injected into the ATm followed by implantation of a pair of cannulae above the LA of *Adcyap1*-2A-Cre mice. The inner and outer diameters of the cannula were 150 μm and 300 μm, respectively. The cannula was fixed to the skull using acrylic cement. During drug infusion, the cannula was connected to a catheter filled with CNO (1 mM) for injection. The other end of the catheter was connected to a Hamilton syringe controlled by an infusion pump to drive the delivery of CNO (500 nL). After infusion, mice were allowed to rest in their home cages for 30 min. Mice were first tested in the “horror play” paradigm to evaluate OBF. One week later, mice were administered CNO 30 min prior to the SEF paradigm, and fear responses were subsequently evaluated. The behavior of each mouse was recorded with cameras. Fear-related responses were quantified using automated software or scored manually by an experimenter blinded to the experimental conditions. The inhibitory effect of CNO on hM4Di-expressing *Adcyap1+* ATm–LA projection neurons was validated with slice physiology.

#### Chemogenetic inactivation of Adcyap1+ ATm neurons

For chemogenetic inactivation of *Adcyap1+* ATm neurons, AAV-DIO-hM4Di-mCherry or AAV-DIO-EYFP was bilaterally injected into the ATm of *Adcyap1*-2A-Cre mice. Behavioral experiments were performed 3 weeks after viral injection. To assess the role of these neurons in OBF memory formation, CNO was administered intraperitoneally 30 min before OBF conditioning. Observer freezing during training was quantified as OBF acquisition, and contextual fear memory was tested 24 h later by re-exposing mice to the conditioning context for 4 min without CNO treatment. To assess their role in memory retrieval, a separate cohort underwent OBF conditioning without CNO and received CNO 30 min before the contextual test the next day. Freezing behavior was recorded and quantified using EthoVision XT 14 software, with immobility lasting more than 1 s classified as freezing.

#### AAV injection and optical fiber implantation

AAV-DIO-ChR2-mCherry was injected unilaterally into the ATm of *Adcyap1*-2A-Cre mice or MGB of *Cck*-IRES-Cre mice. Optical fibers with a 200-μm core diameter (NA = 0.37) were implanted above the corresponding injection sites. For optogenetic activation of the ATm–LA or ATm–VMH circuits, AAV-DIO-ChR2-mCherry was injected into the ATm, and optical fibers were implanted unilaterally above the LA or VMH of *Adcyap1*-2A-Cre mice. The ferrule was secured on the skull with dental cement. After optical fiber implantation, the skin was sutured, and antibiotics were applied to the surgical wound. Before each experiment, laser power at the fiber tip was measured and adjusted to 10 mW. Light-pulse onset, duration, and frequency were controlled using a programmable pulse generator connected to the laser system.

#### Measuring photostimulation-induced real-time place aversion (RTPA)

RTPA was assessed 3–4 weeks after viral injection using a 473-nm laser, with stimulation parameters controlled by a pulse generator. Behavioral responses to photostimulation of *Adcyap1*+ ATm neurons, *Cck*+ MGB neurons, or *Adcyap1*+ ATm terminals in the LA or VMH were evaluated in a two-chamber apparatus. Mice were connected to the laser through an optical patch cable and allowed to explore both chambers freely for 10 min, with residence times in each chamber recorded. The chamber with the longer residence time was defined as the preferred chamber. After 8 h, mice were returned to the same apparatus for a second 10-min exploration session. Light stimulation (20 Hz, 10 mW, 20 ms) was automatically triggered when the mouse entered its preferred chamber. The locomotion of the test mouse in the two-chamber arena was recorded with a camera above the arena. The time spent in each chamber was measured. Viral expression and optical fiber placement were verified histologically after behavioral testing, and only mice with accurate targeting were included in subsequent analyses.

### Behavioral analyses

#### Preparation of behavioral measurements

After AAV injection and optical fiber implantation, the mice were housed individually for 3 weeks. Before the behavioral tests, the mice were handled daily by the experimenters for at least 3 days. On the day of the behavioral test, the mice were transferred to the testing room and habituated to room conditions for 3 h before the experiments started. All apparatus was cleaned with 20% ethanol to eliminate odor cues from other mice. All behavioral tests were conducted during the same circadian period (13:00–19:00). All behaviors were scored by investigators blind to the experimental treatments of the mice.

#### “Horror play” paradigm

Observational fear was assessed using the “horror play” paradigm. The apparatus consisted of two adjacent transparent chambers: a shock chamber and an observer chamber. The shock chamber was equipped with stainless-steel grid floors connected to the foot-shock apparatus, whereas the observer chamber was covered with bedding material. Before the experiment, the observer mouse was individually habituated for 24 h in the observer chamber adjacent to the shock chamber. Food and water were available *ad libitum* during habituation and removed before testing. On the day of the experiment, 6 male C57BL/6J mice served as demonstrators and were placed in the compartment adjacent to the observer. A transparent acrylic partition separated the two compartments while allowing visual, auditory, and olfactory communication. The observer mouse was allowed to freely explore its chamber and investigate the demonstrators for 10 min before stimulation. Subsequently, the demonstrator mice received footshock (1 mA) for a total duration of 1 min, while the observer mouse received no direct stimulation. Behavioral responses were simultaneously recorded using cameras positioned above, in front of, and beside the apparatus. Fear responses were quantified from video recordings obtained during the 1 min baseline period before foot-shock delivery and the subsequent 1 min stimulation period. Behavioral parameters included time spent in the area close to the demonstrators (A1), duration of sniffing directed toward the demonstrators, and duration of freezing. Behavioral responses were quantified using automated software or scored manually by an experimenter blinded to the experimental conditions.

#### “Horror movie” paradigm

To isolate the contribution of each sensory modality, the shock chamber was replaced by a screen that presented recorded footage of demonstrators during foot-shock exposure. Before the experiment, each observer mouse was individually habituated for 24 h in the observer chamber adjacent to the screen. Food and water were available *ad libitum* during habituation and removed before testing. On the day of the experiment, the screen was turned on 10 min before stimulus presentation to allow the observer mouse to freely explore the chamber and investigate the screen. The observer mice were then sequentially exposed to three types of stimuli: audiovisual, auditory-only, and visual-only presentations of the recorded demonstrator foot-shock footage. Each stimulus presentation was separated by an interval of at least 10 min to minimize potential carryover effects. Behavioral responses were simultaneously recorded using cameras positioned above, in front of, and beside the apparatus. Fear responses were quantified from video recordings obtained during the 1 min baseline period before and during the subsequent 1 min stimulation period. Behavioral parameters included time spent in the area close to the screen (A1), duration of sniffing directed toward the screen, and duration of freezing. Behavioral responses were quantified using automated software or scored manually by an experimenter blinded to the experimental conditions.

#### Self-experienced fear (SEF) paradigm

To assess SEF responses, mice were placed in the shock chamber equipped with stainless-steel grid floors connected to the foot-shock apparatus. Behavioral responses were recorded using a video-tracking system. Each mouse was allowed to freely explore for a 2-min baseline period. Subsequently, mice underwent three foot-shock trials (1 mA, 2 s each) without any preceding sensory cue. The three shocks were delivered at 60-s intertrial intervals. Following the final footshock, freezing behavior was quantified during the 1 min period immediately after shock termination.

#### Chronic restraint stress (CRS)

CRS was induced using a modified 50-mL conical tube restraint protocol. Briefly, mice were placed individually into size-adjusted polypropylene centrifuge tubes containing multiple ventilation holes at the tip and along the sides. The available space restricted turning and forward or backward movement without compressing the thorax or abdomen. Restraint was applied for 4 h daily for 14 consecutive days at a fixed daily time to minimize circadian variation. After each session, mice were returned to their home cages with *ad libitum* access to food and water. Control mice were left undisturbed in their home cages for 14 days. Body weight and general condition, including locomotor activity and coat appearance, were monitored daily throughout the procedure. Mice exhibiting respiratory distress, injury, or marked discomfort were immediately removed from the protocol. All procedures were approved by the Institutional Animal Care and Use Committee and conducted in accordance with relevant ethical guidelines.

#### Observational fear (OBF) conditioning and memory test

OBF conditioning was performed as described previously (**Jeon et al., 2010**), with minor modifications. An observer mouse was placed in the conditioning chamber (Context A) adjacent to three demonstrator mice. After 5 min of habituation, the demonstrators received repeated footshocks at 1 mA for 2 s, with 10-s intervals, over a 4-min training period. The observer received no direct stimulation but could detect distress signals from the demonstrators through multimodal sensory cues. Observer and demonstrator mice were neither siblings nor cage mates. Freezing in the observer was recorded throughout training and quantified as the measure of fear acquisition. Observer mice were tested for contextual memory retrieval 24 h later by reintroducing them to the same chamber for 4 min. Freezing in the test mouse was recorded throughout the retrieval session and quantified as the measure of contextual fear memory. Fear generalization was evaluated in Context B, which differed from Context A in visual and tactile cues, including floor texture and wall pattern. The observer was allowed to explore the chamber for 4 min in the absence of foot-shock delivery. Freezing was recorded for 4 min and quantified as the measure of generalized fear. Behavior was recorded with a camera above the arena. Freezing behavior was automatically quantified offline using the immobility function of EthoVision XT 14 software (Noldus Information Technology). Motionless bouts lasting more than 1 s were considered freezing.

#### Open field test

The open field test was performed in white plastic chambers (40 × 40 × 40 cm). Mice were individually placed in the center of the open field arena and allowed to freely explore for 10 min. Locomotor activity and exploratory behavior were recorded using a camera above the arena. The number of center entries, percentage of time spent in the center area, and percentage of distance traveled in the center area were automatically quantified offline using EthoVision XT 14 software (Noldus Information Technology). The center area was defined as the central zone of the arena (20 × 20 cm). The total distance traveled was used as an index of general locomotor activity, while the time spent in the center zone was analyzed as an indicator of anxiety-like behavior in the open field environment.

#### Elevated plus maze test

An elevated plus maze apparatus was used to assess anxiety-like behavior. The maze was grey-painted and consisted of two open arms and two closed arms (30 × 5 cm each). The closed arms were enclosed by opaque walls (15 cm in height), while the open arms had no surrounding walls. The maze was elevated 50 cm above the floor. At the beginning of the test, mice were individually placed at the intersection of an open and a closed arm, facing toward the closed arm. Mice were then allowed to freely explore the maze for 10 min. The time spent in the open and closed arms was recorded using a camera above the arena and analyzed using the EthoVision XT 14 software (Noldus Information Technology). Anxiety-like behavior was assessed by measuring open arm exploration, including the number of open arm entries, percentage of time spent in open arms, and percentage of distance traveled in open arms.

### Cell-type-specific monosynaptic RV tracing

Whole-brain monosynaptic inputs to *Adcyap1+* neurons in the ATm were mapped using a modified RV-based three-virus system (**Wickersham et al., 2007**). The helper vectors AAV-EF1α-DIO-EGFP-2A-TVA and AAV-EF1α-DIO-oRVG were each prepared at 5 × 10^12^ viral particles/mL. The EnvA-pseudotyped, glycoprotein-deleted RV expressing DsRed (RV-EnvA-ΔG-DsRed) was prepared at 5.0 × 10^8^ viral particles/mL. All viral vectors were obtained from Brain VTA (Wuhan, China). A mixture of AAV-EF1α-DIO-EGFP-2A-TVA and AAV-EF1α-DIO-oRVG (1:1, 200 nL) was injected unilaterally into the ATm of *Adcyap1*-2A-Cre mice. Two weeks later, 300 nL of RV-EnvA-ΔG-DsRed was injected at the same coordinates under biosafety level 2 (BSL-2) conditions. Starter neurons were defined as cells within the ATm co-expressing EGFP (from helper AAVs) and DsRed (from RV), whereas monosynaptically connected presynaptic neurons were identified as DsRed-positive, EGFP-negative cells. One week after RV injection, mice were deeply anesthetized and transcardially perfused with saline followed by 4% PFA in PBS. Brains were post-fixed in 4% PFA for 8 h at 4 °C and cryoprotected in PBS containing 30% sucrose until sectioning. Coronal sections at a thickness of 40 μm were prepared using a cryostat (Leica CM1900). Sections were counterstained with DAPI and imaged using an epifluorescence microscope (Olympus VS120) with a 10× objective. For quantification of subregions, boundaries were based on the Allen Institute’s reference atlas. We selectively analyzed retrogradely labeled dense areas. The fractional distribution of total cells labeled with RV was measured.

### Cell-type-specific anterograde tracing

To achieve cell-type-specific anterograde tracing of *Adcyap1+* ATm neurons, AAV-hSyn-DIO-EGFP-Syb2 (200 nL) was injected into the ATm of *Adcyap1*-2A-Cre mice. Mice were housed individually after surgery and maintained for 3 weeks after virus injection. Mice were then transcardially perfused with saline followed by 4% PFA in PBS. Brains were post-fixed in 4% PFA for 8 h and cryoprotected in PBS containing 30% sucrose until sectioning. Coronal sections at a thickness of 40 μm were prepared using a cryostat (Leica CM1900). All sections were collected, immunostained for EGFP, counterstained with DAPI, and imaged using an Olympus VS120 epifluorescence microscope with a 10× objective.

### Slice electrophysiology recordings

#### Acute slice preparation and whole-cell recordings

Acute brain slices were prepared using a previously described protocol **(Liu et al., 2017)**, with minor modifications. Mice were deeply anesthetized with tribromoethanol and subsequently decapitated. Brains were rapidly removed and immersed in ice-cold cutting solution (228 mM sucrose, 11 mM glucose, 26 mM NaHCO_3_, 1 mM NaH_2_PO_4_, 2.5 mM KCl, 7 mM MgSO_4_, and 0.5 mM CaCl_2_). The cutting solution was continuously bubbled with 95% O_2_ and 5% CO_2_.

Coronal slices containing the ATm or LA were cut at a thickness of 400 μm using a vibratome (VT1200S, Leica Microsystems). Slices were transferred to oxygenated artificial cerebrospinal fluid (ACSF) (125 mM NaCl, 2.5 mM KCl, 1.25 mM NaH_2_PO_4_, 1.0 mM MgCl_2_, 25 mM NaHCO_3_, 15 mM glucose, and 2.0 mM CaCl_2_). The ACSF was continuously bubbled with 95% O_2_ and 5% CO_2_ and adjusted to approximately 305 mOsm and pH 7.4. Slices were incubated at 28 °C for 30 min and subsequently maintained at room temperature for at least 30 min before transfer to the recording chamber. During experiments, slices were continuously perfused with oxygenated ACSF at 1 mL/min. The acute brain slices were visualized under a 40× Olympus water immersion lens, differential interference contrast optics (Olympus Inc., Japan), and a CCD camera.

Patch pipettes were pulled from borosilicate glass capillary tubes (Cat. #64-0793, Warner Instruments, Hamden, CT, USA) using a PC-10 micropipette puller (Narishige Inc., Tokyo, Japan). The resistance of recording pipettes was 3–3.5 MΩ. For current-clamp recordings, pipettes were filled with an internal solution containing 135 mM K-methanesulfonate, 10 mM HEPES, 1 mM EGTA, 1 mM Na-GTP, and 4 mM Mg-ATP (pH 7.4). For voltage-clamp recordings, pipettes were filled with a cesium-based internal solution containing 135 mM CsCl, 10 mM HEPES, 1 mM EGTA, 2 mM QX-314 chloride, 1 mM Na-GTP, and 4 mM Mg-ATP (pH 7.4). Whole-cell current and voltage signals were acquired using a MultiClamp 700B amplifier and Clampex 10 data acquisition software (Molecular Devices). Recordings were initiated after establishment of the whole-cell configuration and equilibration of the intracellular solution with the cytoplasm. Series resistance was compensated to 10–15 MΩ, and recordings with series resistance exceeding 15 MΩ were excluded from subsequent analysis.

#### Optogenetically evoked synaptic currents

Optical stimulation was delivered through a 200-μm-diameter optical fiber positioned approximately 500 μm above the slice. Laser power was adjusted to 5 mW prior to each experiment, and pulse timing, duration, and frequency were controlled using a programmable pulse generator attached to the laser system. Light-evoked postsynaptic currents were recorded from LA neurons in response to single 2-ms light pulses delivered to ChR2-mCherry-expressing ATm axons. Monosynaptic responses were isolated by adding tetrodotoxin (TTX, 1 μM) and 4-aminopyridine (4-AP, 20 μM) to the ACSF. Receptor contributions were evaluated by bath application of APV (50 μM), CNQX (20 μM), or picrotoxin (PTX, 50 μM), as indicated.

#### Pharmacological assessment of LA neuronal excitability

To determine the direct effects of glutamate and PACAP on LA neuronal excitability, sodium glutamate (200 μM) or PACAP1-38 (200 nM) was applied by bath perfusion. LA slices were first perfused with ACSF until a stable baseline was established. Perfusion was then switched to ACSF containing the indicated compound while membrane potential and action potential firing were continuously recorded. Changes in neuronal excitability were quantified by comparing firing frequency and membrane potential between baseline and drug-application periods.

### Immunohistochemical analysis

Mice were anesthetized with tribromoethanol and transcardially perfused with saline followed by 4% PFA in PBS. To preserve antigenicity, brains were not post-fixed after perfusion and were transferred directly to PBS containing 30% sucrose for cryoprotection. Coronal sections were cut at a thickness of 40 μm and incubated overnight in blocking buffer containing 10% goat or donkey serum and 0.7% Triton X-100 in PBS. Sections were then incubated with primary antibodies diluted in blocking buffer for 6 h at room temperature. Primary antibodies are listed in the Supplementary Table 3. After three washes in PBS containing 0.7% Triton X-100, sections were incubated with secondary antibodies (tagged with Cy2, Cy3, or Cy5; dilution 1:500; Life Technologies Inc.). Sections were washed three additional times with washing buffer, counterstained with DAPI, rinsed with PBS, mounted on Super Frost slides, and coverslipped with mounting medium. Images were acquired using an Olympus VS120 epifluorescence microscope equipped with a 10× objective or a Zeiss LSM 800 confocal microscope equipped with 20× and 63× oil-immersion objectives. To avoid signal bleed-through, samples were excited sequentially with 405-, 488-, and 561-nm lasers. Signal intensity was monitored in high/low display mode to avoid pixel saturation. Confocal images were analyzed using ImageJ.

### RNAscope

#### RNAscope in situ hybridization

The method for RNA in situ hybridization followed our published work **(Chen et al., 2020).** Mice were anesthetized with tribromoethanol and transcardially perfused with diethyl pyrocarbonate (DEPC)-treated PBS, followed by 4% PFA prepared in DEPC-treated PBS. Brains were removed, post-fixed overnight in 4% PFA at 4 °C, and cryoprotected overnight in 30% sucrose prepared in DEPC-treated PBS. Brain tissues were sectioned at a thickness of 15 μm using a cryostat and mounted on SuperFrost Plus® slides (Fisher Scientific, 12-550-15). Sections were air-dried and stored at −80 °C until analysis. RNAscope *in situ* hybridization was performed according to the manufacturer’s instructions using the RNAscope® Multiplex Fluorescent Reagent Kit v2 (ACD Bio).

#### RNAscope-based detection of Fos-labeled neurons

*Fos* mRNA expression was used to identify behaviorally activated neuronal populations associated with OBF responses across the mouse brain. Test mice were exposed to the “horror play” paradigm for 30 min, whereas control mice were placed in the same experimental apparatus for 30 min but were not exposed to the “horror play” stimulus. Two hours after behavioral exposure, the mice were perfused with saline, followed by 4% paraformaldehyde (PFA) in phosphate-buffered saline (PBS). Brains were post-fixed in 4% PFA for 2 h and then incubated in PBS containing 30% sucrose until they sank to the bottom. Brain tissues were sectioned at a thickness of 15 μm using a cryostat and mounted on SuperFrost Plus® slides (Fisher Scientific, 12-550-15). Sections were air-dried and stored at −80 °C until analysis. RNAscope in situ hybridization was performed according to the manufacturer’s instructions using the RNAscope® Multiplex Fluorescent Reagent Kit v2 (ACD Bio). Three-channel RNAscope assays were used to detect *Fos*, *Adcyap1*, and *Cck* mRNA transcripts in the same tissue sections. Sections were washed three times in PBS and counterstained with DAPI (Sigma, D9542, 5 mg/mL, 1:1 000 dilution). Images were acquired using an Olympus VS120 epifluorescence microscope equipped with a 10× objective or a Zeiss LSM 800 confocal microscope equipped with 20× and 63× oil-immersion objectives. Confocal images were analyzed using ImageJ.

#### Combined RNAscope and immunohistochemistry

After completion of the RNAscope procedure, sections were blocked for 1 h at room temperature in PBS containing 10% goat serum. Sections were then incubated overnight at 4 °C with rabbit anti-GFP primary antibody (1:500, Abcam, ab290). After washing in PBS, sections were incubated for 2 h at room temperature with Alexa Fluor 488-conjugated goat anti-rabbit IgG secondary antibody (1:500). Sections were washed three times in PBS and counterstained with DAPI (Sigma, D9542, 5 mg/mL, 1:1 000 dilution). Images were acquired using an Olympus VS120 epifluorescence microscope equipped with a 10× objective or a Zeiss LSM 800 confocal microscope equipped with 20× and 63× oil-immersion objectives. Confocal images were analyzed using ImageJ.

### Quantitative RT-PCR analyses in single cells

Quantitative single-cell RT-PCR was used to assess CRS-associated transcriptional changes in neurons from the ATm and LA. Mice were subjected to CRS for 4 h per day for 14 consecutive days, as described above. Single-cell collection and molecular analysis were performed as described previously **(Fuccillo et al., 2015)**. Briefly, acute brain slices were prepared as described above. Individual ATm or LA neurons were identified under visual guidance, aspirated by patch pipettes, transferred into a PCR tube, and snap-frozen on dry ice for further analysis. Reverse transcription and pre-amplification were carried out using a single-cell qPCR kit (Thermo Fisher Scientific, Cat# 4458237) according to the protocol supplied by the manufacturer. Quantitative PCR was conducted on a QuantStudio 6 Real-Time PCR instrument (Applied Biosystems) using AceQ Universal U+ Probe Master Mix V2 (Vazyme, Q513). FAM-labeled, gene-specific TaqMan primers and probes were used to quantify *Adcyap1* (Mm.PT.58.31241204) and *Adcyap1r1* (Mm.PT.58.32800544), which were pre-designed and obtained from Integrated DNA Technologies. Gapdh (Integrated DNA Technologies, Mm.PT.39a.1) served as the internal control. Relative mRNA expression levels were calculated using the ΔCt method after normalization of target-gene Ct values to Gapdh **(Livak and Schmittgen, 2001)**.

### Quantitative RT-PCR analyses in brain tissues

Quantitative RT-PCR was performed to evaluate virus-mediated overexpression efficiency in the target brain regions. Virus-infected brain regions were carefully dissected under a fluorescence microscope. Dissected brain tissues were homogenized in 0.5 mL RNA lysis buffer (RZ) using a tissue homogenizer. Total RNA was extracted using the RNAsimple Total RNA Kit (TIANGEN, Beijing, China) according to the manufacturer’s instructions. RNA concentration and purity were determined using a spectrophotometer. Equal amounts of total RNA were reverse-transcribed into cDNA using a reverse transcription kit. Quantitative real-time PCR was performed using SYBR Green-based chemistry on a real-time PCR system. Relative mRNA expression levels were normalized to β-actin and calculated using the 2^-ΔΔCt^ method.

### Cell counting strategies

The cell-counting strategies are summarized in Supplementary Table 1. For counting cells in the different brain regions, 40-μm coronal sections were collected. Five evenly spaced (200 μm) sections were sampled for immunohistochemistry to label cells positive for different markers. Fluorescent images (10× objective, Olympus FV1200 microscope) were acquired from the brain regions, followed by cell counting with ImageJ software using the particle analysis algorithm. Cell counting was performed by a researcher blind to experimental conditions.

## QUANTIFICATION AND STATISTICAL ANALYSIS

All experiments were performed using anonymized samples, and experimenters were blinded to experimental conditions for mice. Statistical analyses were performed using Student’s *t*-test, with *n* representing the number of animals or cells. Detailed information on statistical analyses is provided in the Figure legends and Supplementary Table 2. All statistical comparisons were conducted using data from at least three biologically independent experimental replicates. All data are shown as mean ± standard error of the mean (SEM).

## RESULTS

### “Horror play” and “horror movie” paradigms for evoking OBF

To investigate OBF, we established a “horror play” paradigm comprising two adjacent cages. Cage 1 contained six freely moving demonstrator mice standing on a metal grid for delivering electrical footshock, whereas Cage 2 contained a single freely moving observer mouse (**Fig. 1A**). Before foot-shock delivery, the observer remained predominantly in the area close to the demonstrators (A1) and intermittently engaged in sniffing behavior (**Fig. 1B, *left,* Supplementary Video 1**). Upon application of footshock, the demonstrators displayed pronounced trauma-related behaviors, including running, jumping, and squeaking (**Supplementary Video 1**). In response to the trauma-related behaviors in demonstrators, the observer rapidly retreated to the area far from the demonstrators (A2) and exhibited intermittent freezing, a canonical innate fear response (**Fig. 1B, *middle*, Supplementary Video 1**). After cessation of the footshock, the trauma-related behaviors in the demonstrators subsided, and the observer mouse gradually returned to A1 (**Fig. 1B, *right*, Supplementary Video 1**). Behavioral quantification showed that the observation of the trauma-related behaviors in the demonstrators significantly increased the observer’s freezing time while reducing time for sniffing and time spent in A1 (**Fig. 1C**). To test whether these fear-related responses in the observer indeed represent OBF, we synaptically silenced ACC neurons by expressing light chain of tetanus neurotoxin (TeNT) in ACC neurons (**Supplementary Fig. 1A**). TeNT has been used as a molecular tool to cleave synaptobrevin 2 and block neurotransmitter release (**Xu and Südhof, 2013**; **Shang et al., 2018**). Synaptic inactivation of ACC neurons by TeNT significantly reduced fear-related responses evoked by the “horror play” paradigm (**Supplementary Fig. 1B**), thus validating the effectiveness of the “horror play” paradigm to evoke OBF (**Jeon et al., 2010**).

**Fig. 1.**
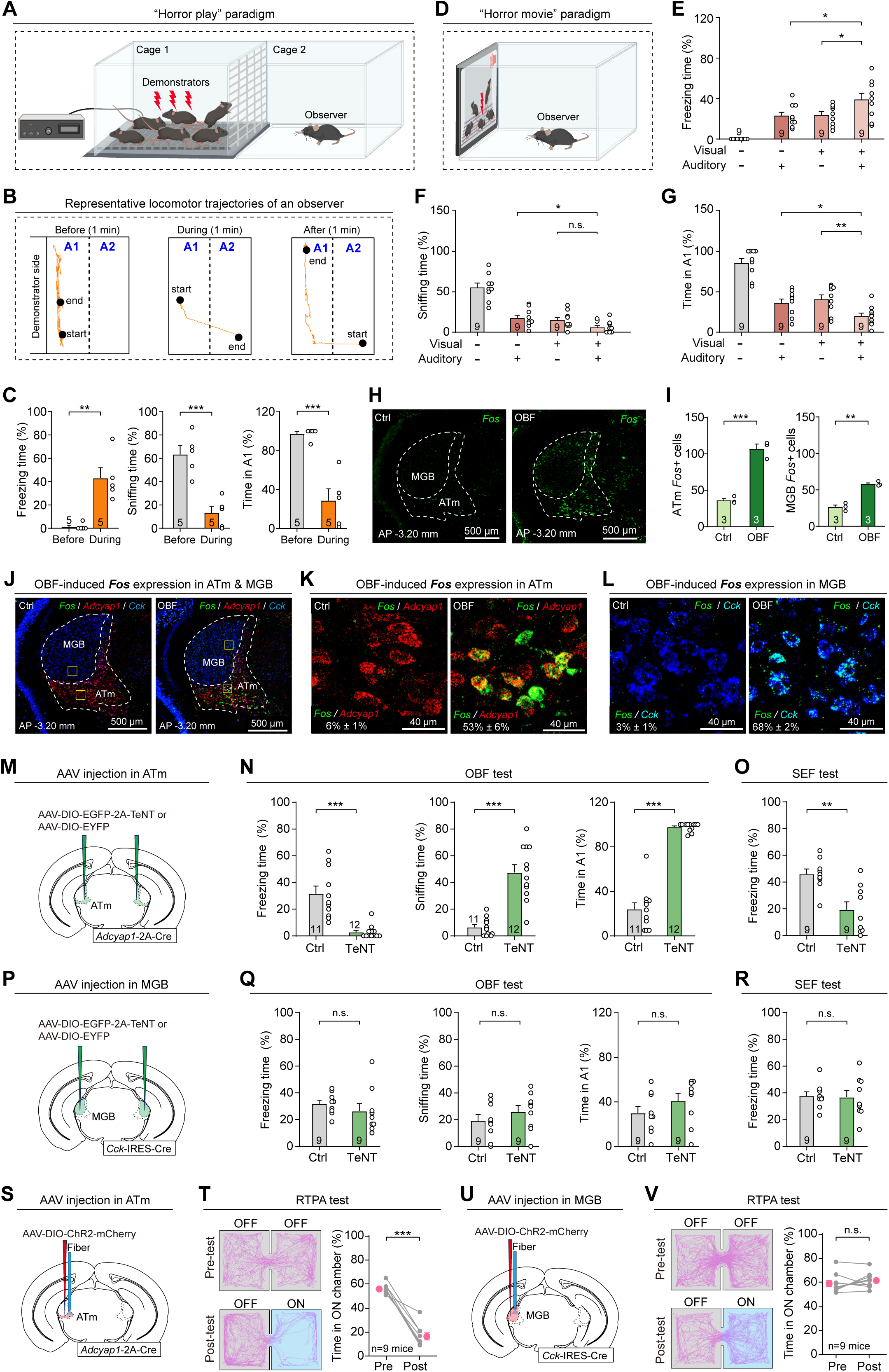
*Adcyap1+* ATm neurons are required for both OBF and SEF in mice. **A** Schematic diagram showing the “horror play” paradigm, in which 6 demonstrator mice receive foot-shock for 1 min. **B** Representative locomotor trajectories of an observer mouse before, during, and after foot-shock on demonstrators. **C** Quantification of freezing time, sniffing time, and time spent in area A1 before and during the foot-shock session. **D** Schematic diagram showing the “horror movie” paradigm, which was the recorded footage of demonstrators during foot-shock exposure. **E–G** Quantification of freezing time (E), sniffing time (F), and time spent in A1 (G) in observer mice in response to auditory, visual, or audiovisual component of the “horror movie” paradigm. **H, I** Representative coronal brain sections (H) and quantitative analyses (I), showing *Fos* expression in the ATm and MGB induced by exposure to “horror play” paradigm. **J** Representative coronal brain sections showing *Fos*, *Adcyap1*, and *Cck* expression in the ATm and MGB. **K** Representative micrographs showing colocalization of *Fos* and *Adcyap1* mRNA in the ATm under Ctrl (*left*) and OBF (*right*) conditions, with colocalization percentages indicated in the graphs. **L** Representative micrographs showing colocalization of *Fos* and *Cck* mRNA in the MGB under Ctrl (*left*) and OBF (*right*) conditions, with colocalization percentages indicated in the graphs. **M, P** Schematic diagrams showing bilateral AAV injections into the ATm of *Adcyap1*-2A-Cre mice (M) or the MGB of *Cck*-IRES-Cre mice (P). **N, O** Quantification of OBF (N) and SEF (O) responses in mice without and with TeNT-mediated blockade of synaptic output from *Adcyap1+* ATm neurons. **Q, R** Quantification of OBF (Q) and SEF (R) responses in mice without and with TeNT-mediated blockade of synaptic output from *Cck+* MGB neurons. **S, U** Schematic diagrams showing AAV injection and optical fiber implantation for ChR2-mediated photostimulation of *Adcyap1+* ATm neurons (S) and *Cck+* MGB neurons (U). **T, V** Representative locomotor trajectories (*left*) and quantification (*right*) of RTPA induced by photostimulation of *Adcyap1+* ATm neurons (T) and *Cck+* MGB neurons (V). Scale bars are indicated in the graphs. Numbers of mice (C, E–G, I, N, O, Q, R, T, and V) are indicated in corresponding panels. Data in (C, E–G, I, N, O, Q, R, T, and V) are presented as mean ± SEM. Statistical comparisons were performed using Student’s *t*-test (\**P* < 0.05, \*\**P* < 0.01, \*\*\**P* < 0.001, n.s. *P* > 0.05). See also Supplementary Fig. 1 and Supplementary Table 2.

As OBF in the “horror play” paradigm may be evoked by auditory cues, visual cues, or both, we next developed a “horror movie” paradigm to isolate the contribution of each sensory modality. In the “horror movie” paradigm, Cage 1 was replaced with a screen that presented recorded footage of demonstrators during foot-shock exposure (**Fig. 1D**). Presentation of either the auditory or visual component alone was sufficient to elicit a significant fear response in the observer, whereas combined audiovisual presentation produced a stronger response than either component alone (**Fig. 1E–G**). These findings show that auditory and visual cues in the “horror movie” paradigm can independently evoke OBF, whereas their combined presentation strengthens the behavioral response, suggesting that OBF engages neurons capable of integrating threat-associated information across sensory modalities.

### *Adcyap1*+ ATm neurons play a critical role in OBF responses

Our previous work demonstrated that glutamatergic neurons in the ATm respond to both visual and auditory stimuli (**Y. Wang et al., 2023**), raising a possible role of the ATm neurons in OBF. We found that exposure to the “horror play” paradigm induced *Fos* mRNA expression in the ATm and, to a lesser extent, the medial geniculate body (MGB) (**Fig. 1H, I**). *Adcyap1*-expressing cells were localized primarily in the ATm, whereas *Cck*-expressing cells were detected in the MGB (**Fig. 1J**). Following the “horror play” paradigm, *Fos* mRNA was detected in 53% of *Adcyap1+* ATm cells and 68% of *Cck+* MGB neurons (**Fig. 1 K, L**), suggesting that both populations were recruited during OBF.

To determine the functional contribution of each neuronal population, we injected AAV-DIO-EGFP-2A-TeNT into the ATm of *Adcyap1*-2A-Cre mice (**Fig. 1M**) or the MGB of *Cck*-IRES-Cre mice (**Fig. 1P**), resulting in expression of EGFP and TeNT selectively in *Adcyap1+* ATm neurons (**Supplementary Fig. 1C–E**) or *Cck+* MGB neurons (**Supplementary Fig. 1F– H**), respectively. TeNT-mediated synaptic blockade of *Adcyap1+* ATm neurons impaired OBF and also reduced SEF elicited by footshock (**Fig. 1N, O**). In contrast, TeNT-mediated synaptic blockade of *Cck*+ MGB neurons did not alter OBF or SEF (**Fig. 1Q, R**). Thus, synaptic output from *Adcyap1+* ATm neurons, but not *Cck+* MGB neurons, was required for OBF and SEF responses.

Next, we employed optogenetic manipulation to further test the functional significance of these neuronal populations. We injected AAV-DIO-ChR2-mCherry into the ATm of *Adcyap1*-2A-Cre mice and implanted optical fibers above the injection site (**Fig. 1S, Supplementary Fig. 1I**). Similarly, AAV-DIO-ChR2-mCherry was injected into the MGB of *Cck*-IRES-Cre mice, followed by fiber implantation above the injection site (**Fig. 1U, Supplementary Fig. 1J**). The effectiveness of light pulses to elicit action potential firing in ChR2+ neurons was validated in acute brain slices (**Supplementary Fig. 1K, L**). Photostimulation of *Adcyap1*+ ATm neurons induced real-time place aversion (RTPA) (**Fig. 1T, Supplementary Video 2**), whereas activation of *Cck*+ MGB neurons failed to elicit RTPA (**Fig. 1V, Supplementary Video 3**). These findings identify *Adcyap1*+ ATm neurons as an aversive thalamic population required for OBF and SEF responses.

Neurons expressing Calbindin 1 (Calb1) and Calbindin 2 (Calb2) in the lateral thalamus have previously been implicated in sensory processing (**Cai et al., 2019**; **Barsy et al., 2020**). We therefore investigated the relationship between these neuronal populations and *Adcyap1*+ ATm neurons. Results indicated that *Adcyap1* expression partially overlapped with both Calb1 and Calb2, but did not fully coincide with either marker (**Supplementary Fig. 1M– P**). Therefore, *Adcyap1*+ neurons constitute a molecularly distinct, partially overlapping subpopulation within the thalamic circuits that are involved in OBF and SEF.

### *Adcyap1*+ ATm neurons encode both observed and self-experienced threats

To determine how *Adcyap1+* ATm neurons respond to sensory stimuli that induce OBF, we monitored their population calcium activity using fiber photometry. AAV-DIO-GCaMP7 was injected into the ATm of *Adcyap1*-2A-Cre mice, followed by optical fiber implantation above the injection site (**Supplementary Fig. 2A**). *Adcyap1*+ ATm neurons exhibited robust responses to footshock (Peak ΔF/F_0_ = 40% ± 3%) (**Fig. 2A–C, Supplementary Video 4**) and to the audiovisual stimulus in the “horror movie” paradigm (19% ± 1%) (**Fig. 2D–F, Supplementary Video 5**). Presentation of the auditory or visual component alone also elicited calcium responses (auditory, 12% ± 1%; visual, 8% ± 1%) (**Fig. 2G–I, Supplementary Video 6**; **Fig. 2J–L, Supplementary Video 7**). Quantitative analyses showed that the amplitudes of calcium responses elicited by auditory or visual component alone were lower than those evoked by combined audiovisual stimulation (auditory versus audiovisual, *p*= 0.0006; visual versus audiovisual, *p*= 3.01E−7, Student’s t-test). These findings indicate that *Adcyap1*+ ATm neurons respond to both footshock that induce SEF and audiovisual stimuli that evoke OBF.

**Fig. 2.**
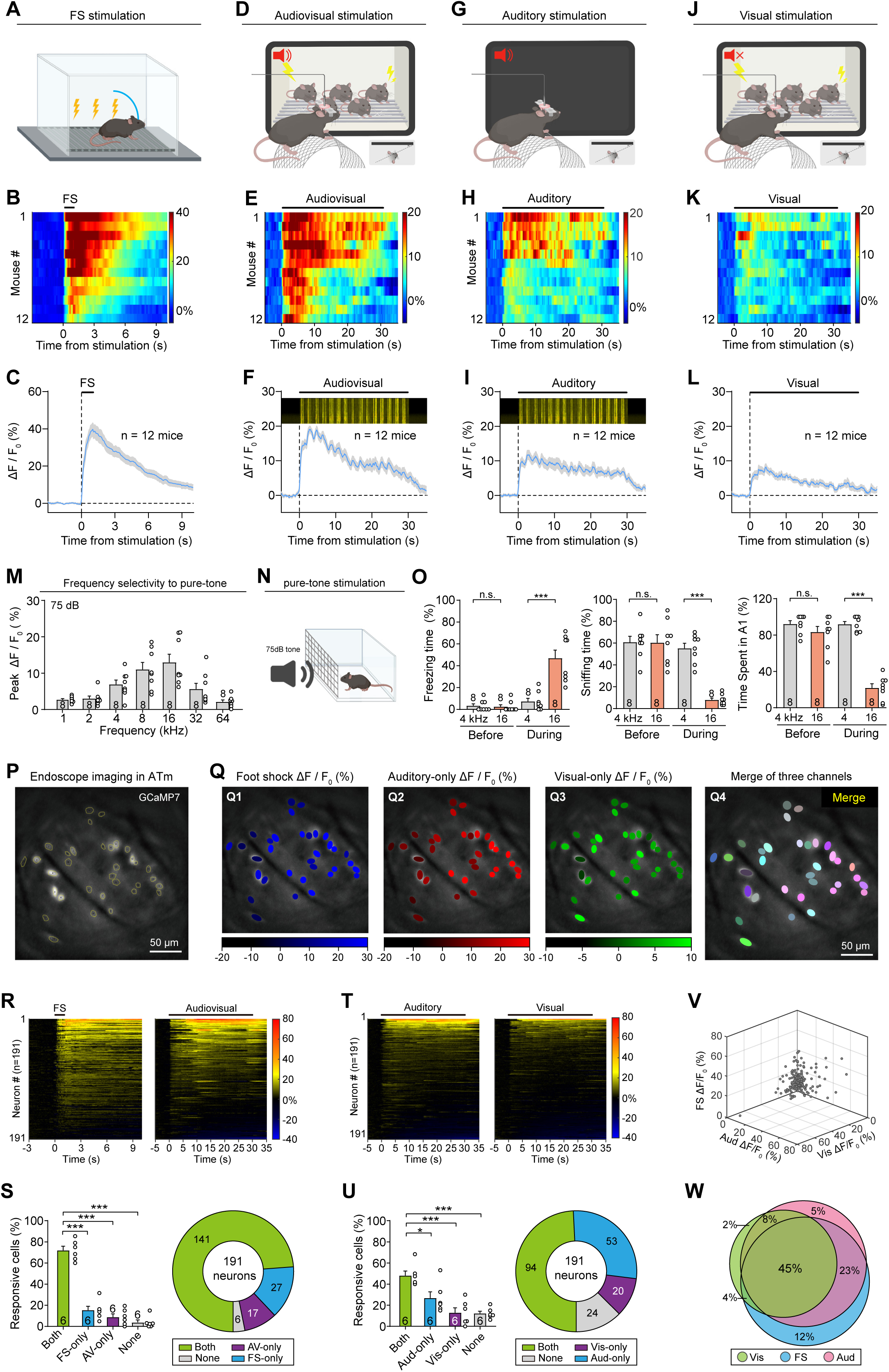
*Adcyap1+* ATm neurons encode sensory stimuli that evoke OBF and SEF. **A–C** Schematic diagram (A), heatmap (B), and average GCaMP trace (C) of *Adcyap1+* ATm neurons in response to foot-shock stimulation (1 mA, 1 s). **D–F** Schematic diagram (D), heatmap (E), and average GCaMP trace (F) of *Adcyap1+* ATm neurons in response to audiovisual presentation of the “horror movie”. Inset shows the spectrogram of the auditory component. **G–I** Schematic diagram (G), heatmap (H), and average GCaMP trace (I) of *Adcyap1+* ATm neurons in response to auditory-only presentation of the “horror movie”. Inset shows the spectrogram of the auditory component. **J–L** Schematic diagram (J), heatmap (K), and average GCaMP trace (L) of *Adcyap1+* ATm neurons in response to visual-only presentation of the “horror movie”. **M** Quantification of peak ΔF/F_0_ responses of *Adcyap1*+ ATm neurons during presentation of 75 dB pure tones at different frequencies. **N** Schematic diagram showing the behavioral paradigm for measuring auditory-evoked defensive responses in observer mice. **O** Quantification of freezing time (*left*), sniffing time (*middle*), and time spent in area A1 (*right*) during exposure to 4- or 16-kHz 75 dB pure tones. **P** An endoscope imaging field, showing GCaMP-expressing *Adcyap1+* ATm neurons. **Q** The imaging field from (P), showing heatmap-coded responses of *Adcyap1+* ATm neurons to multisensory stimuli. Q1–Q3, Heatmaps showing peak responses of individual neurons to foot-shock (Q1), auditory stimulation (Q2), and visual stimulation (Q3). Q4, merged heatmap of Q1–Q3 showing overlap among neuronal responses to the three sensory stimuli. **R** Heatmaps showing GCaMP responses from 191 *Adcyap1+* ATm neurons in six mice to foot-shock (FS) stimulation (*left*) and audiovisual stimulation of the “horror movie” paradigm (*right*), aligned to stimulus onset. **S** Quantification of the percentage (*left*) and number (*right*) of neurons responsive to both foot-shock and audiovisual stimuli (Both), responsive only to foot-shock (FS-only), responsive only to audiovisual stimulation (AV-only), or not responsive to foot-shock or audiovisual stimulation (None). **T** Heatmaps showing GCaMP responses from 191 *Adcyap1+* ATm neurons in six mice to auditory-only (*left*) and visual-only (*right*) stimulation of the “horror movie” paradigm, aligned to stimulus onset. **U** Quantification of the percentage (*left*) and number (*right*) of neurons responsive to both auditory and visual stimuli (Both), only to auditory stimulus (Aud-only), only to visual stimulus (Vis-only), or neither stimulus (None). **V** Three-dimensional data plot showing distribution of responses to visual, auditory and foot-shock stimuli. **W** Quantification of percentage of neurons responsive to foot-shock (FS), visual (Vis), or auditory (Aud) stimuli, showing multisensory integration properties in 86 (45%) neurons among the 191 *Adcyap1+* ATm neurons. Scale bars are indicated in the graphs. Numbers of mice (C, F, I, L, M, O, S, U) are indicated in the corresponding panels. Data in (C, F, I, L, M, O, S, U) are presented as mean ± SEM. Statistical analyses in (O, S, U) were performed using Student’s *t*-test (\**P* < 0.05, \*\**P* < 0.01, \*\*\**P* < 0.001, n.s. *P* > 0.05). See also Supplementary Fig. 2 and Supplementary Table 2.

To test whether *Adcyap1*+ ATm neurons may act as alarm detectors that respond to fear-relevant auditory stimuli, we next assessed their frequency tuning to pure-tone auditory stimuli. The spectrum analysis of mouse squeaks evoked by footshock showed that the energy is concentrated at 2−60 kHz (**Supplementary Fig. 2B**). Accordingly, we presented 75 dB pure-tone stimuli (1, 2, 4, 8, 16, 32, or 64 kHz) to the mice, and found that stimuli at 16 kHz evoked the strongest neuronal responses (**Fig. 2M**; **Supplementary Fig. 2C–E**). Consistent with this preference, wild-type mice exhibited stronger freezing responses to tones at 16 kHz than at 4 kHz (**Fig. 2N, O**). These results suggest that *Adcyap1*+ ATm neurons preferentially respond to auditory stimuli at a frequency of 16 kHz that lead to pronounced fear responses.

To test how single *Adcyap1+* ATm neurons respond to threatening sensory stimuli, we performed calcium imaging to resolve stimulus-evoked responses at single-cell resolution in mice with a head-mounted miniature endoscope and an implanted gradient index (GRIN) lens (**Ghosh et al., 2011**) (**Supplementary Fig. 2F, G**). Notably, individual *Adcyap1+* ATm neurons appeared to respond to more than one type of sensory stimulus (**Fig. 2P, Q**). Among the 191 *Adcyap1*+ ATm neurons recorded from 6 mice, responses to footshock (FS) and the audiovisual (AV) stimulus in the “horror movie” paradigm were robust (**Fig. 2R**) but showed a weak correlation (R^2^=0.1187; **Supplementary Fig. 2H**). Neurons with peak ΔF/F_0_ values exceeding 5% were defined as stimulus-responsive. Based on this criterion, ∼74% of cells responded to both footshock and the audiovisual stimulus in the “horror movie” paradigm (141/191 cells), whereas ∼14% responded only to footshock (27/191 cells) and ∼9% responded only to the “horror movie” stimulus (17/191 cells) (**Fig. 2S**). The predominance of neurons responsive during OBF and SEF (74%) supports “mirror-like” response properties in *Adcyap1+* ATm neurons. To distinguish this upstream population from “emotional mirror neurons” in the ACC (**Carrillo et al., 2019**), we termed this population “sensory mirror neurons”.

Moreover, we used endoscopic imaging at single-cell resolution to measure the responses of *Adcyap1*+ ATm neurons to auditory and visual components of the “horror movie” paradigm (**Fig. 2T**). Visual and auditory response amplitudes were weakly correlated across neurons (**Supplementary Fig. 2I**). The percentages of neurons responding to either sensory modality were quantified for each mouse (**Fig. 2U, *left***). Approximately 49% of recorded cells responded to both modalities (94/191 cells), whereas ∼28% responded only to auditory cues (53/191 cells) and ∼11% responded only to visual cues (20/191 cells) (**Fig. 2U, *right***). These findings indicate that nearly half of *Adcyap1+* ATm neurons show multisensory responsiveness to threat-related auditory and visual cues.

Finally, we quantified the responses of individual neurons to footshock, visual stimulus, and auditory stimulus (**Fig. 2V**). Among the 191 *Adcyap1*+ ATm neurons, 86 neurons (∼45%) exhibited robust multisensory responses to footshock (FS), auditory stimulus (Aud), and visual stimulus (Vis) (**Fig. 2W**). These results indicate that nearly half of *Adcyap1+* ATm neurons can integrate multisensory cues that trigger both OBF and SEF.

### Circuit architecture supporting multisensory integration in *Adcyap1*+ ATm neurons

To define the afferent circuitry that underlies multisensory integration of *Adcyap1*+ ATm neurons, we performed monosynaptic retrograde tracing using a recombinant glycoprotein-deleted rabies virus (RV) (**Wickersham et al., 2007**) (**Supplementary Fig. 3A, B**). *Adcyap1*+ ATm neurons received monosynaptic inputs from neurons in brainstem regions, including the superior colliculus (SC), inferior colliculus (IC), and lateral parabrachial nucleus (LPB) primarily in the ipsilateral hemisphere (**Supplementary Fig. 3C, E**). The SC and IC are major midbrain regions for visual (**Goldberg and Wurtz, 1972**; **Liu et al., 2022**) and auditory processing (**Morest and Oliver, 1984**; **Casseday et al., 2002**), respectively. The LPB receives somatosensory signals from the spinal dorsal horn (**Cechetto et al., 1985**; **Chiang et al., 2019**). These anatomical connections suggest that the SC, IC, and LPB may provide visual, auditory, and nociceptive signals to the ATm, respectively.

To test this hypothesis, we used projection-specific fiber photometry recordings to characterize sensory responses of ATm-projecting neurons within each upstream region. AAV2-retro-Cre and AAV-DIO-GCaMP7 were ipsilaterally injected into the ATm and SC, respectively, followed by optical fiber implantation above the optic nerve layer (Op) (**Fig. 3A**, **Supplementary Fig. 3F**) or the intermediate layer (In) (**Fig. 3D, Supplementary Fig. 3G**) of the SC. ATm-projecting Op neurons in the SC showed minimal responses to footshock or the auditory component of the “horror movie” paradigm but responded robustly to the visual component of the “horror movie” paradigm (**Fig. 3B, C**), suggesting preferential transmission of visual information. In contrast, ATm-projecting In neurons in the SC showed robust responses to visual, auditory, and nociceptive stimuli (**Fig. 3E, F**), consistent with multimodal sensory processing in the intermediate layer of the SC (**Meredith and Stein, 1986**).

**Fig. 3.**
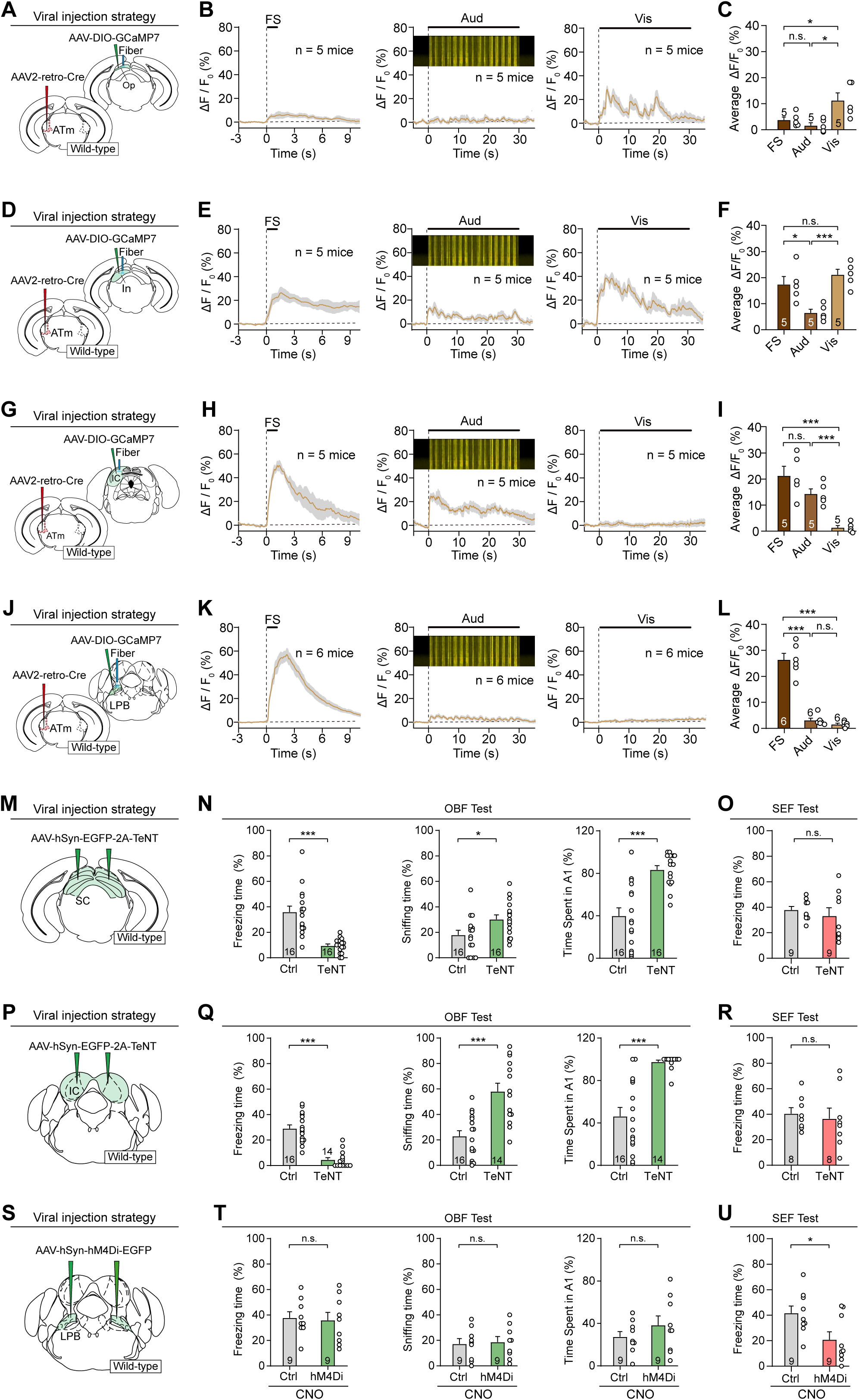
Sensory signals from the SC, IC, and LPB converge in the ATm. **A** Schematic diagram showing viral injection strategy for recording ATm-projecting neurons in the optic nerve layer (Op) of the SC. **B** Average GCaMP response trace of ATm-projecting neurons in the optic nerve layer of the SC to foot-shock stimulation (*left*), auditory-only presentation of the “horror movie” (*middle*), and visual-only presentation of the “horror movie” (*right*). Inset shows the spectrogram of the auditory component. **C** Quantification of average GCaMP responses of ATm-projecting neurons in the optic nerve layer of the SC to each sensory stimulus. **D** Schematic diagram showing viral injection strategy for recording ATm-projecting neurons in the intermediate layer (In) of the SC. **E** Average GCaMP response trace of ATm-projecting neurons in the intermediate layer of the SC to foot-shock stimulation (*left*), auditory-only presentation of the “horror movie” (*middle*), and visual-only presentation of the “horror movie” (*right*). **F** Quantification of average GCaMP responses of ATm-projecting neurons in the intermediate layer of the SC to each sensory stimulus. **G** Schematic diagram showing viral injection strategy for recording ATm-projecting neurons in the IC. **H** Average GCaMP response trace of ATm-projecting IC neurons to foot-shock stimulation (*left*), auditory-only presentation of the “horror movie” (*middle*), and visual-only presentation of the “horror movie” (*right*). **I** Quantification of average GCaMP responses of ATm-projecting IC neurons to each sensory stimulus. **J** Schematic diagram showing viral injection strategy for recording ATm-projecting neurons in the LPB. **K** Average GCaMP response trace of ATm-projecting LPB neurons to foot-shock stimulation (*left*), auditory-only presentation of the “horror movie” (*middle*), and visual-only presentation of the “horror movie” (*right*). **L** Quantification of average GCaMP responses of ATm-projecting LPB neurons to each sensory stimulus. **M** Schematic diagram showing viral injection strategy for TeNT-mediated synaptic inactivation of SC neurons. **N, O** Quantification of OBF (N) and SEF (O) responses in control mice (Ctrl) and mice with TeNT-mediated blockade of synaptic output from SC neurons. **P** Schematic diagram showing viral injection strategy for TeNT-mediated synaptic inactivation of IC neurons. **Q, R** Quantification of OBF (Q) and SEF (R) responses in control mice (Ctrl) and mice with TeNT-mediated blockade of synaptic output from IC neurons. **S** Schematic diagram showing viral injection strategy for hM4Di-mediated inactivation of LPB neurons. **T, U** Quantification of OBF (T) and SEF (U) responses in control mice (Ctrl) and mice with chemogenetic inhibition of LPB neurons. Numbers of mice (B, C, E, F, H, I, K, L, N, O, Q, R, T, and U) are indicated in corresponding panels. Data in (B, C, E, F, H, I, K, L, N, O, Q, R, T, and U) are presented as mean ± SEM. Statistical comparisons in (C, F, I, L, N, O, Q, R, T, and U) were performed using Student’s *t*-test (\**P* < 0.05, \*\*\**P* < 0.001, n.s. *P* > 0.05). See also Supplementary Fig. 3 and Supplementary Table 2.

The same projection-specific recording strategy was applied to ATm-projecting neurons in the IC (**Fig. 3G, Supplementary Fig. 3H**) and LPB (**Fig. 3J, Supplementary Fig. 3I**). ATm-projecting IC neurons responded strongly to footshock and auditory stimulation but weakly to visual stimulation (**Fig. 3H, I**), suggesting that the IC–ATm pathway primarily conveys auditory and nociceptive information (**Aitkin et al., 1978**). In contrast, ATm-projecting LPB neurons were robustly activated by footshock but responded minimally to auditory or visual component of the “horror movie” paradigm (**Fig. 3K, L**), suggesting selective transmission of nociceptive signals. Together, these findings demonstrate that *Adcyap1*+ ATm neurons receive convergent inputs from brainstem regions with distinct sensory response profiles, providing a circuit basis for the properties of multisensory integration in these “sensory mirror neurons”.

We then examined how these upstream regions contribute to OBF and SEF. AAV-EGFP-2A-TeNT was injected into the SC (**Fig. 3M**, **Supplementary Fig. 3J**) or IC (**Fig. 3P**, **Supplementary Fig. 3K**) of wild-type mice to block synaptic output from each region. TeNT-mediated synaptic blockade of either the SC or IC impaired OBF without affecting SEF (SC: **Fig. 3N, O**; IC: **Fig. 3Q, R**). Conversely, chemogenetic inhibition of LPB neurons using AAV-hM4Di-EGFP reduced SEF but had no detectable effect on OBF (**Fig. 3S–U**, **Supplementary Fig. 3L**). Collectively, these results indicate that SC and IC pathways preferentially support the OBF, whereas the LPB pathway primarily contributes to the SEF.

### Downstream *Adcyap1+* ATm–LA circuitry to mediate OBF and SEF

We next mapped the downstream pathways through which *Adcyap1+* ATm neurons mediate OBF and SEF. AAV-DIO-EGFP-Syb2 was injected into the ATm of *Adcyap1*-2A-Cre mice (**Supplementary Fig. 4A1**), resulting in EGFP-Syb2-labeled axon terminals in multiple brain regions (**Supplementary Fig. 4A2–12**). Quantification of EGFP-Syb2+ axon terminal intensity revealed particularly prominent innervation in the LA, ventromedial hypothalamic nucleus (VMH), and other brain regions (**Supplementary Fig. 4B**). The LA is essential for associative fear learning and cue-evoked defensive responses (**Rogan et al., 1997**; **Johansen et al., 2011**), whereas the VMH primarily controls innate defensive behavior (**Canteras, 2002**; **Wang et al., 2015**). These projection patterns suggest that the *Adcyap1+* ATm–LA and ATm–VMH pathways may contribute to the OBF and SEF.

To test this possibility, we compared the behavioral relevance of these two pathways. AAV-DIO-ChR2-mCherry was injected into the ATm of *Adcyap1*-2A-Cre mice, followed by optical fiber implantation above either the LA or the VMH (**Fig. 4A, C**). Photostimulation of *Adcyap1+* ATm terminals in the LA elicited robust RTPA, whereas stimulation of terminals in the VMH produced no detectable RTPA (**Fig. 4B, D**). Thus, activation of the *Adcyap1*+ ATm–LA projection carries negative valence and may contribute to the OBF and SEF.

**Fig. 4.**
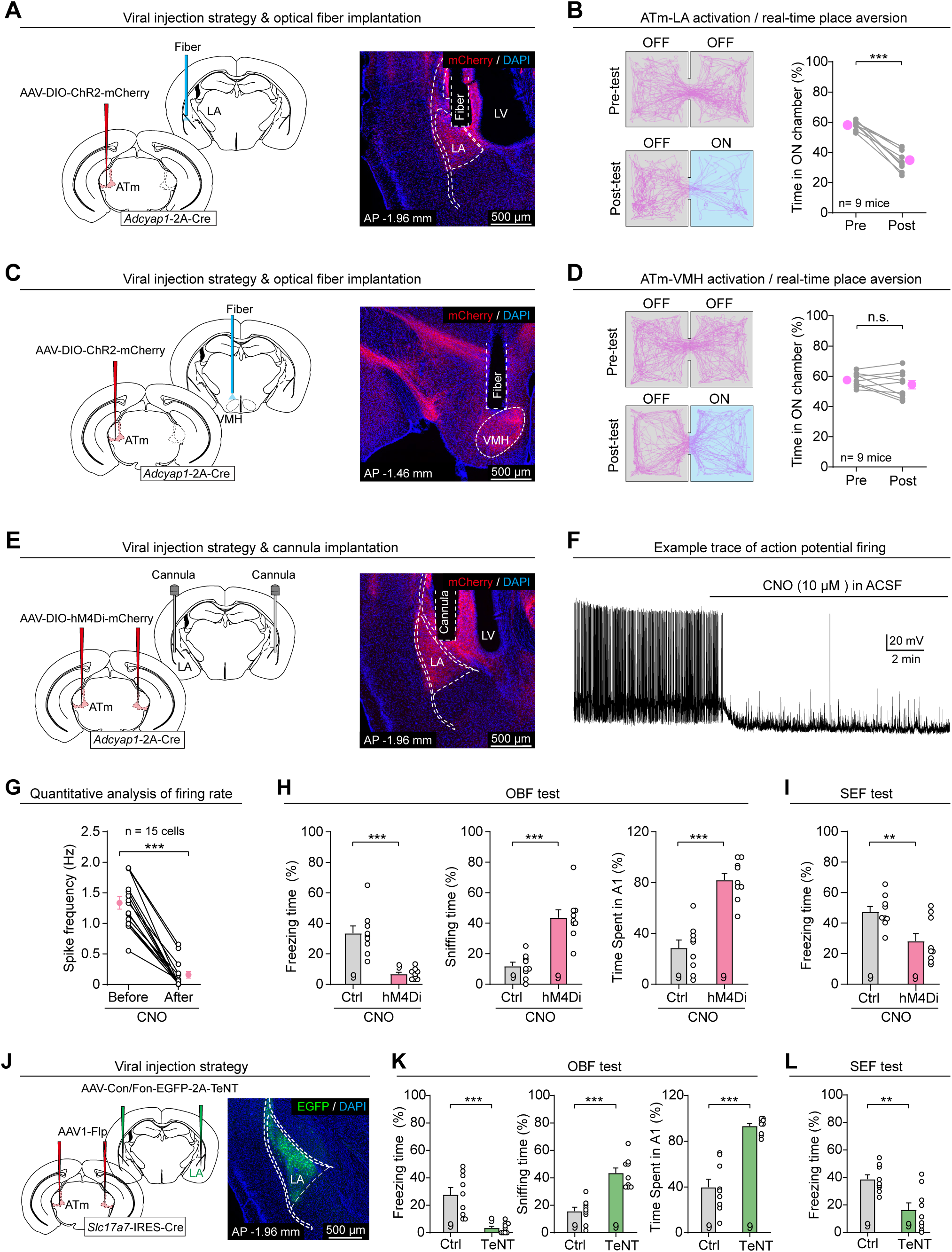
*Adcyap1*+ ATm–LA pathway is required for both OBF and SEF. **A** Schematic diagram (*left*) and representative coronal brain section (*right*) showing optical fiber implantation above ChR2-mCherry-labeled *Adcyap1+* ATm axon terminals in the LA. **B** Representative locomotor trajectories (*left*) and quantification (*right*) of RTPA evoked by photostimulation of ChR2-mCherry-labeled *Adcyap1*+ ATm axon terminals in the LA. **C** Schematic diagram (*left*) and representative coronal brain section (*right*) showing optical fiber implantation above ChR2-mCherry-labeled *Adcyap1*+ ATm axon terminals in the VMH. **D** Representative locomotor trajectories (*left*) and quantification (*right*) of RTPA during photostimulation of ChR2-mCherry-labeled *Adcyap1*+ ATm axon terminals in the VMH. **E** Schematic diagram (*left*) and representative coronal brain section (*right*) showing cannula implantation above hM4Di-mCherry-labeled *Adcyap1*+ ATm terminals in the LA for chemogenetic inhibition of the ATm–LA pathway. **F, G** Representative action potential trace (F) and quantification of firing rate (G) showing CNO-mediated inhibition of action potential firing in *Adcyap1*+ ATm neurons in acute brain slices. **H, I** Quantification of OBF (H) and SEF (I) responses in control mice (Ctrl) and mice with chemogenetic inhibition of the *Adcyap1+* ATm–LA pathway. **J** Schematic diagram (*left*) and representative coronal brain section (*right*) showing intersectional targeting of *Slc17a7*+ LA neurons receiving input from the ATm, as indicated by EGFP expression. **K, L** Quantification of OBF (K) and SEF (L) responses in control mice (Ctrl) and mice with TeNT-mediated blockade of synaptic output from ATm-recipient *Slc17a7*+ LA neurons. Scale bars are indicated in the graphs. Numbers of mice (B, D, H, I, K, and L) or cells (G) are indicated in corresponding panels. Data in (B, D, G, H, I, K, and L) are presented as mean ± SEM. Statistical comparisons in (B, D, G, H, I, K, and L) were performed using Student’s *t*-test (\**P* < 0.05, \*\**P* < 0.01, \*\*\**P* < 0.001, n.s. *P* > 0.05). See also Supplementary Fig. 4 and Supplementary Table 2.

We next tested whether the *Adcyap1*+ ATm–LA pathway is required for OBF and SEF. AAV-DIO-hM4Di-mCherry was bilaterally injected into the ATm of *Adcyap1*-2A-Cre mice, followed by implantation of guide cannulae above the LA (**Fig. 4E**). In acute brain slices, CNO application in the artificial cerebrospinal fluid (ACSF) effectively suppressed action potential firing in ATm neurons (**Fig. 4F, G**). Local infusion of CNO into the LA, which may inhibit the *Adcyap1+* ATm–LA pathway, impaired both OBF and SEF (**Fig. 4H, I**). To further test the role of the ATm–LA pathway in OBF and SEF, we synaptically blocked ATm-innervated LA neurons by using AAV1-mediated anterograde transsynaptic approach (**Zingg et al., 2017**). AAV1-Flp and AAV-Con/Fon-EGFP-2A-TeNT were bilaterally injected into the ATm and LA of *Slc17a7*-IRES-Cre mice, respectively. This intersectional strategy resulted in EGFP and TeNT expression in *Slc17a7*+ LA neurons innervated by the ATm (**Fig. 4J**). Blocking synaptic output from this neuronal population similarly impaired OBF and SEF (**Fig. 4K, L**). Together, these results establish that the *Adcyap1*+ ATm–LA pathway is required for OBF and SEF responses.

### PACAP release from *Adcyap1*+ ATm neurons promotes fear memory formation

The preceding experiments established that *Adcyap1*+ ATm neurons act as sensory mirror neurons to mediate multisensory-evoked OBF via the ATm–LA pathway. We next examined whether this neuronal population contributes to OBF memory formation in mice, by expressing hM4Di-mCherry selectively in *Adcyap1+* ATm neurons (**Fig. 5A**). During training, an observer mouse witnessed demonstrators receiving repeated footshocks (1 mA, 2 s) at 10-s intervals over 4 min (**Jeon et al., 2010**). CNO-mediated chemogenetic inactivation of *Adcyap1*+ ATm neurons during training impaired OBF (**Fig. 5B**) and subsequent retrieval of fear memory (**Fig. 5C**). In addition, chemogenetic inactivation of *Adcyap1*+ ATm neurons 30 min before contextual memory test did not impair fear memory (**Fig. 5D–F**). Thus, *Adcyap1*+ ATm neurons play an essential role selectively in memory formation but not memory retrieval.

**Fig. 5.**
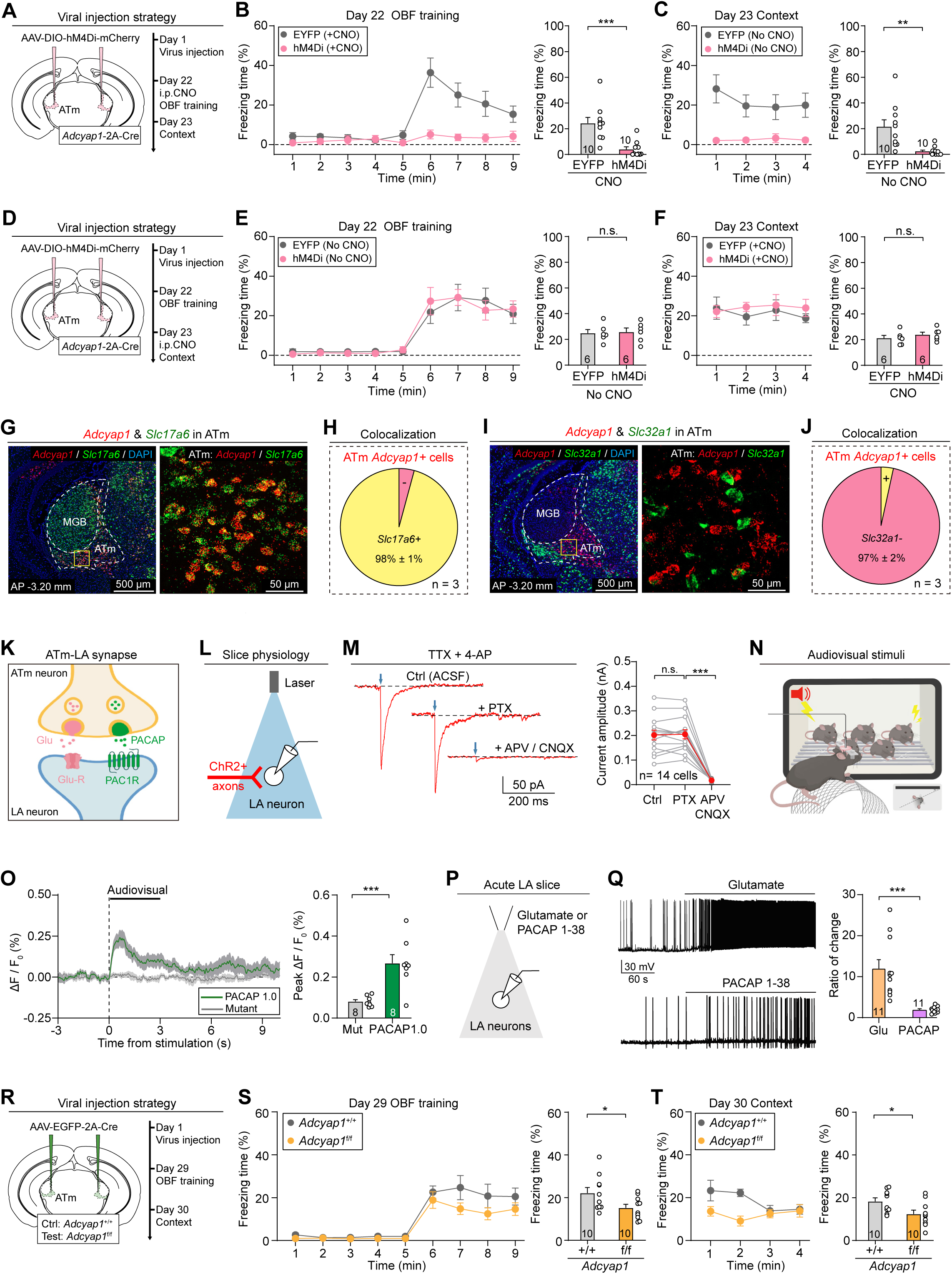
PACAP released in the LA promotes OBF memory formation. **A** Schematic diagram (*left*) and timeline (*right*) showing viral injection strategy, timing for CNO-mediated chemogenetic manipulation, and behavioral testing. **B** Time course of freezing (*left*) and cumulative freezing duration (*right*) during OBF training in mice with chemogenetic manipulation. **C** Time course of freezing (*left*) and cumulative freezing duration (*right*) during memory retrieval test in mice without chemogenetic manipulation. **D** Schematic diagram (*left*) and timeline (*right*) showing viral injection strategy, timing for CNO-mediated chemogenetic manipulation, and behavioral testing. **E** Time course of freezing (*left*) and cumulative freezing duration (*right*) during OBF training in mice without chemogenetic manipulation. **F** Time course of freezing (*left*) and cumulative freezing duration (*right*) during memory retrieval test in mice with chemogenetic manipulation. **G** Representative coronal brain section (*left*) and higher-magnification image (*right*) showing *Adcyap1* and *Slc17a6* mRNA expression in the ATm of wild-type mice. **H** Quantification of the proportion of *Adcyap1+* ATm neurons co-expressing *Slc17a6*. **I** Representative coronal brain section (*left*) and higher-magnification image (*right*) showing *Adcyap1* and *Slc32a1* mRNA expression in the ATm of wild-type mice. **J** Quantification of the proportion of *Adcyap1+* ATm neurons co-expressing *Slc32a1*. **K** Schematic diagram showing proposed co-release of glutamate and PACAP from axon terminals of *Adcyap1*+ ATm neurons and activation of postsynaptic glutamate receptors (GluRs) and PAC1 receptors, respectively. **L** Schematic diagram showing whole-cell recording of light-evoked postsynaptic currents (PSCs) from LA neurons during photostimulation of ChR2-mCherry-labeled *Adcyap1*+ ATm axon terminals in acute brain slices. **M** Representative traces (*left*) and quantification (*right*) of light-evoked PSC amplitude before and after application of picrotoxin (PTX, 50 μM) or APV (50 μM)/CNQX (20 μM). **N** Schematic diagram showing fiber photometry recording of GRAB-PACAP signals in the LA during audiovisual presentation of the “horror movie” in head-fixed mice. **O** Average GRAB-PACAP response trace (*left*) and quantification of peak fluorescence change (*right*) during audiovisual stimulation. **P** Schematic diagram showing whole-cell recording from LA neurons during bath application of glutamate or PACAP 1-38 in acute brain slices. **Q** Representative action potential traces (*left*) and quantification of changes in firing rate (*right*) during application of 200 μM glutamate (*top*) or 200 nM PACAP 1-38 (*bottom*) in LA neurons. **R** Schematic diagram (*left*) and timeline (*right*) showing ATm-specific deletion of *Adcyap1* and subsequent behavioral testing. **S** Time course of freezing (*left*) and cumulative freezing duration (*right*) during OBF training in mice with and without *Adcyap1* deletion in ATm. **T** Time course of freezing (*left*) and cumulative freezing duration (*right*) during memory retrieval test in the conditioning context 24 h after training. Scale bars are indicated in the graphs. Numbers of mice (B, C, E, F, H, J, O, S, T) or cells (M and Q) are indicated in corresponding panels. Data in (B, C, E, F, H, J, M, O, Q, S, T) are presented as mean ± SEM. Statistical comparisons in (B, C, E, F, M, O, Q, S, T) were performed using Student’s *t*-test (\**P* < 0.05, \*\**P* < 0.01, \*\*\**P* < 0.001; n.s. *P* > 0.05). See also Supplementary Fig. 5 and Supplementary Table 2.

To explore how *Adcyap1*+ ATm neurons contribute to OBF memory formation, we characterized the neurotransmitter phenotypes of these neurons. Most *Adcyap1*+ neurons expressed *Slc17a6* that encodes VGLUT2 (**Fig. 5G, H**), whereas few expressed *Slc32a1* that encodes VGAT (**Fig. 5I, J**). These results suggest that *Adcyap1*+ ATm neurons are predominantly glutamatergic and may release both glutamate and PACAP (**Fig. 5K**). To test this hypothesis, we examined neurotransmitter release from *Adcyap1*+ ATm terminals in the LA with slice physiology. AAV-DIO-ChR2-mCherry was injected into the ATm of *Adcyap1*-2A-Cre mice. In acute LA slices, we applied photostimulation on ChR2-mCherry+ axons and recorded light-evoked postsynaptic currents from LA neurons (**Fig. 5L**). Brief light pulses (473 nm, 5 mW, 2 ms) elicited robust postsynaptic currents that were abolished selectively by the glutamate receptor antagonists APV (50 μM) and CNQX (20 μM), showing glutamatergic transmission from *Adcyap1+* ATm terminals to LA neurons (**Fig. 5M**). To monitor PACAP release in the LA, we injected AAV-GRAB-PACAP1.0 (**H. Wang et al., 2023**) in the LA of wild-type mice and implanted optical fiber above the injection site (**Supplementary Fig. 5A**). Exposure to audiovisual stimulation significantly increased GRAB-PACAP signals in LA neurons, whereas a mutant GRAB-PACAP sensor showed no response to audiovisual stimulation (**Fig. 5N, O**). These physiological data, together with the robust *Adcyap1+* ATm–LA projection, suggest that *Adcyap1+* ATm neurons release PACAP in the LA.

We then assessed the effect of PACAP on LA neuronal excitability, using glutamate as a positive control (**Fig. 5P**). In acute brain slices containing the LA, glutamate perfusion (200 μM) in ACSF potently increased action potential firing in LA neurons. Notably, PACAP 1-38 (200 nM) also enhanced firing, although the effect was smaller than that produced by glutamate (**Fig. 5Q**). These findings indicate that PACAP exerts an excitatory effect on LA neurons and may complement fast glutamatergic transmission during fear learning.

Finally, we tested whether ATm-derived endogenous PACAP contributes to OBF and associated memory formation. AAV-EGFP-2A-Cre was injected into the ATm of *Adcyap1*^f/f^ mice to selectively delete *Adcyap1* in this region (**Fig. 5R**). This strategy efficiently reduced *Adcyap1* expression in the ATm without altering *Adcyap1* mRNA levels in other brain regions such as the dentate gyrus (DG) (**Supplementary Fig. 5B–D**). ATm-specific *Adcyap1* deletion produced a modest but significant reduction in OBF (**Fig. 5S**) and impaired subsequent fear memory (**Fig. 5T**). Together, these results show that ATm-derived PACAP enhances LA neuronal excitability and contributes to OBF and subsequent memory formation.

### Enhanced PACAP release by chronic stress contributes to fear memory generalization

Both PACAP and its receptor PAC1 have been implicated in stress-induced neuropsychiatric disorders, such as PTSD (**Ressler et al., 2011**), raising the possibility that *Adcyap1*-encoded PACAP in sensory mirror neurons contributes to maladaptive fear processing after chronic stress. To test this hypothesis, we subjected the mice to chronic restraint stress (CRS; 4 h per day for 14 consecutive days) and subsequently evaluated their contextual fear discrimination after OBF training (**Fig. 6A**). Mice with and without CRS exhibited similar freezing responses during OBF training (**Fig. 6B**) and during recall in the conditioning context 24 h later (**Fig. 6C**). However, when tested in an altered context 48 h after training, stressed mice exhibited substantially greater freezing responses than control mice (**Fig. 6D**). To quantify their ability to discriminate between the conditioning context and altered context, we calculated a discrimination index (DI), defined as the difference in freezing between the conditioning and the altered context, divided by the sum of freezing in both contexts (**Xu and Südhof, 2013**). The CRS mice displayed a significant reduction in DI (**Fig. 6E**), suggesting that CRS indeed induces generalized fear memory in mice. Open-field and elevated plus-maze tests further confirmed that the CRS protocol induced an anxiety-like state (**Supplementary Fig. 6A–F**). These findings indicate that chronic stress does not significantly alter fear acquisition or recall in the conditioning context but promotes fear generalization to an altered context.

**Fig. 6.**
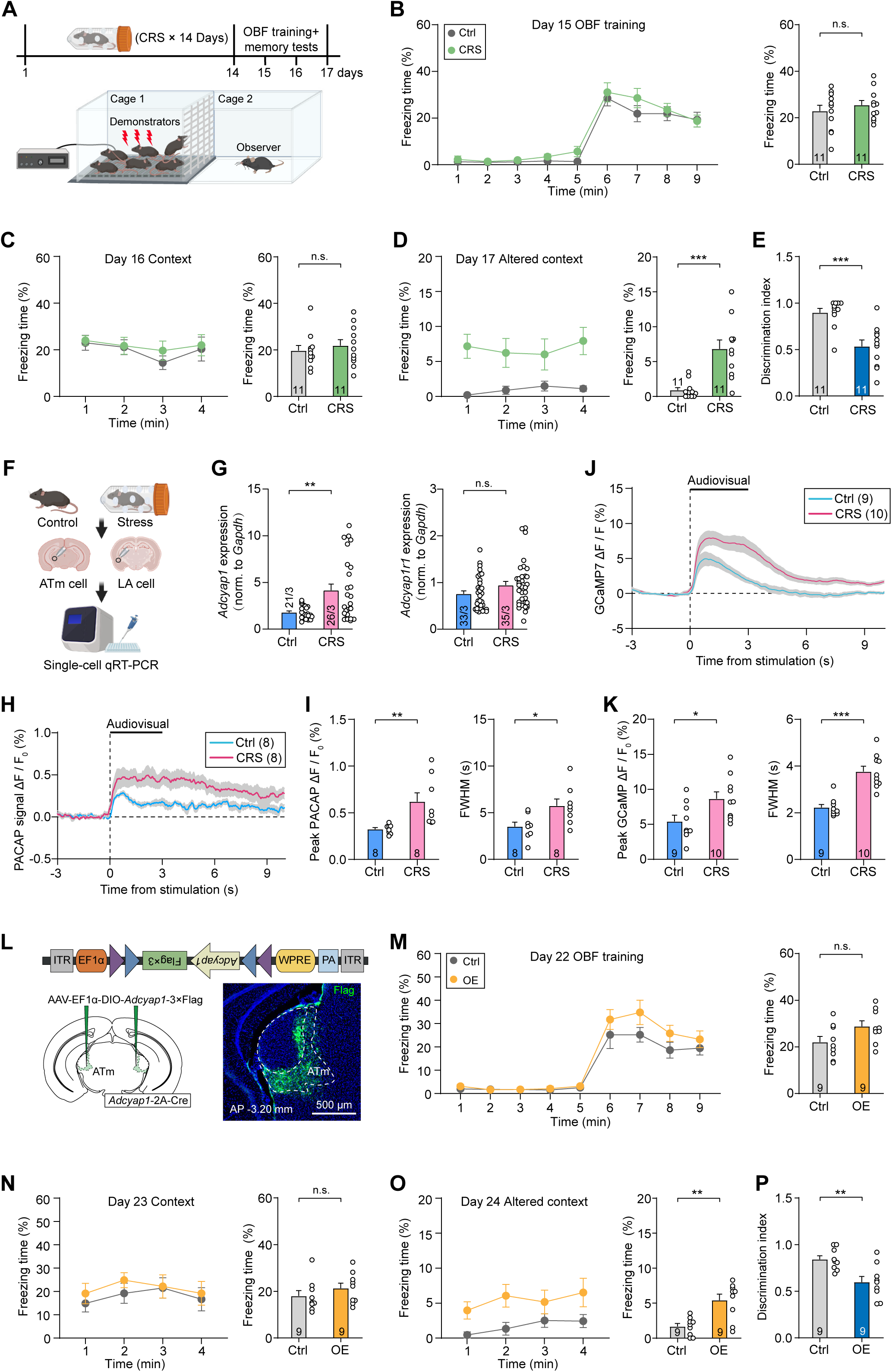
CRS induces OBF memory generalization by increasing *Adcyap1* expression in the ATm. **A** Schematic diagram and timeline showing an observer mouse subjected to CRS (4 h/day for 14 consecutive days) followed by OBF conditioning and contextual fear memory test. **B** Time course of freezing (*left*) and cumulative freezing duration (*right*) during OBF training in control and CRS mice. **C** Time course of freezing (*left*) and cumulative freezing duration (*right*) during the memory retrieval test in the conditioning context 24 h after training. **D** Time course of freezing (*left*) and cumulative freezing duration (*right*) during testing in the altered context 48 h after training. **E** Quantification of the discrimination index (DI) in control and CRS mice, defined as the difference in freezing percentage between the conditioning and altered contexts divided by the sum of the two values. **F** Schematic diagram showing quantitative single-cell RT-PCR analysis of ATm and LA neurons from control and CRS mice. **G** Quantification of *Adcyap1* mRNA expression in EYFP-labeled *Adcyap1+* ATm neurons (*left*) and *Adcyap1r1* mRNA expression in LA neurons (*right*), normalized to *Gapdh*, in control and CRS mice. **H** Average GRAB-PACAP response trace (ΔF/F_0_) aligned to audiovisual stimulus onset in control and CRS mice. **I** Quantification of GRAB-PACAP response amplitude (*left*) and full width at half maximum (FWHM) (*right*) in control and CRS mice. **J** Average GCaMP response trace (ΔF/F₀) aligned to audiovisual stimulus onset in control and CRS mice. **K** Quantification of GCaMP response amplitude (*left*) and FWHM (*right*) in control and CRS mice. **L** Schematic diagram and representative image showing viral injection strategy for *Adcyap1* overexpression in *Adcyap1*+ ATm neurons. **M** Time course for freezing (*left*) and cumulative freezing duration (*right*) during OBF training in control mice and mice with *Adcyap1* overexpression (OE) in *Adcyap1*+ ATm neurons. **N** Time course for freezing (*left*) and cumulative freezing duration (*right*) during memory retrieval test conducted 24 h after training in control mice and mice with *Adcyap1* overexpression (OE) in *Adcyap1*+ ATm neurons. **O** Time course for freezing (*left*) and cumulative freezing duration (*right*) in the altered context 48 h after training in control mice and mice with *Adcyap1* overexpression (OE) in *Adcyap1*+ ATm neurons. **P** Quantification of the DI between the conditioning and altered contexts in control mice and mice with *Adcyap1* overexpression (OE) in *Adcyap1*+ ATm neurons. Scale bars and numbers of mice (B–E, H–K, M–P) or cells (G) are indicated in corresponding panels. Data in (B–E, G–K, M–P) are presented as mean ± SEM. Statistical comparisons in (B–E, G, I, K, M–P) were performed using Student’s *t*-test (\**P* < 0.05, \*\**P* < 0.01, \*\*\**P* < 0.001, n.s. *P* > 0.05). See also Supplementary Fig. 6 and Supplementary Table 2.

We next explored the transcriptional changes of *Adcyap1* in the ATm of CRS-treated mice. In acute brain slices from control and CRS-treated mice, we collected EYFP-labeled *Adcyap1+* ATm neurons and performed quantitative single-cell RT-PCR (**Fig. 6F**). CRS significantly increased *Adcyap1* mRNA levels in individual *Adcyap1*+ ATm neurons (**Fig. 6G, *left***). In contrast, *Adcyap1r1* expression in individual LA neurons remained unchanged (**Fig. 6G, *right***). These results suggest that chronic stress increases *Adcyap1* expression in ATm neurons without altering *Adcyap1r1* expression in LA neurons.

We next asked whether increased *Adcyap1* expression in the ATm was accompanied by stronger PACAP signaling in the LA. The GRAB-PACAP sensor was expressed in LA neurons in wild-type mice (**Supplementary Fig. 6G**), and GRAB-PACAP signals were monitored during audiovisual stimulation. Compared with control mice, CRS-treated mice exhibited PACAP responses with greater magnitude and longer duration in the LA (**Fig. 6H, I**), indicating enhanced PACAP release. As PACAP excites LA neurons (**Fig. 5Q**), we predicted that enhanced PACAP release in CRS-treated mice may lead to stronger activation of LA neurons during audiovisual stimulation. To test this possibility, we monitored GCaMP signals in the LA neurons with fiber photometry (**Supplementary Fig. 6H**). Indeed, GCaMP signals in the LA were potentiated in CRS-treated mice, with greater amplitude and longer duration (**Fig. 6J, K**). These results suggest that chronic stress enhances PACAP release in the LA, resulting in stronger activation of LA neurons.

Next, we tested whether elevated *Adcyap1* expression in the ATm was sufficient to induce fear memory generalization. AAV-DIO-*Adcyap1*-3×Flag with low titer (5 × 10^10^ viral particles/mL) was injected into the ATm of *Adcyap1*-2A-Cre mice, resulting in a ∼2.6-fold increase in *Adcyap1* expression at 48 hours after viral injection (**Fig. 6L**; **Supplementary Fig. 6I**). In these mice, *Adcyap1* overexpression did not alter freezing during OBF training (**Fig. 6M**) or recall in the conditioning context 24 h later (**Fig. 6N**). However, *Adcyap1* overexpression increased freezing in the altered context (**Fig. 6O**) and reduced the DI (**Fig. 6P**). These findings indicate that increased *Adcyap1* expression in the ATm is sufficient to impair contextual discrimination and promote fear generalization.

## DISCUSSION

OBF enables humans and animals to acquire threat information from conspecifics without direct exposure to danger. When exaggerated, OBF may lead to a maladaptive affective state and contribute to PTSD. Despite considerable progress in delineating the corticolimbic mechanisms, how the sensory signals of observed threats are integrated into the fear-processing center to produce fear representation shared between self and others remains unclear. In this study, we showed that *Adcyap1+* ATm neurons are required for OBF (**Fig. 7A**). These neurons encode both observed and self-experienced threats by integrating multisensory inputs, and then relay shared threat representations to the LA (**Fig. 7B**). Importantly, PACAP signaling in the *Adcyap1*+ ATm–LA circuit exerts a dual role by facilitating adaptive fear memory formation under physiological conditions (**Fig. 7C**) but promoting pathological fear generalization after chronic stress (**Fig. 7D**).

**Fig. 7.**
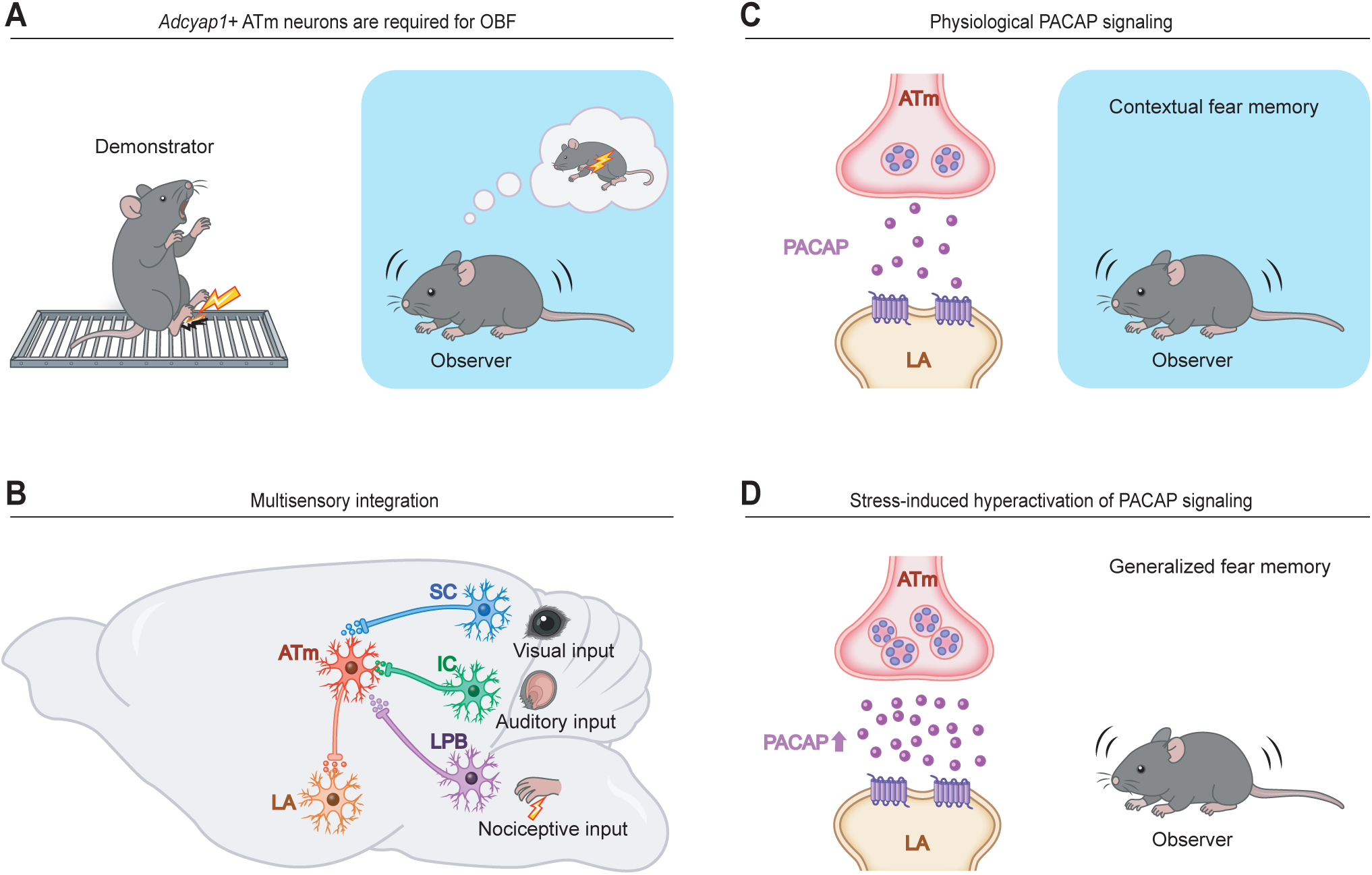
Summary graph illustrating *Adcyap1+* ATm neurons to gate OBF and stress-induced fear memory generalization. **A** A “horror play” paradigm to study observational fear in mice. An observer detects threat-related visual and auditory cues emitted by the foot-shocked demonstrator, eliciting fear responses and supporting the formation of observational fear memory. **B** Multisensory integration. *Adcyap1+* neurons in the ATm receive convergent threat-related inputs from the SC, IC, and LPB. SC conveys predominantly threat-relevant visual information, IC provides threat-related auditory information, and LPB relays nociceptive information. Integration of these multimodal inputs enables ATm neurons to represent both observational and directly experienced fear. *Adcyap1+* ATm neurons project to the LA, forming a thalamic pathway that relays shared threat representations to the amygdala. **C** Physiological PACAP signaling. Within the ATm–LA pathway, activation of ATm terminals induces PACAP release in the LA, linking sensory integration in ATm to neuromodulatory control of fear memory. Under physiological conditions, PACAP signaling supports contextual fear memory. **D** Stress-induced hyperactivation of PACAP signaling. Chronic stress enhances PACAP signaling from ATm terminals in the LA, producing stronger neuromodulatory drive within the ATm–LA pathway and promoting generalized fear memory.

### Extending the framework of OBF to the stage of sensory processing

Early studies established OBF in rodents as a robust model of emotional contagion and identified the ACC as a central component of the underlying circuitry (**Jeon et al., 2010**). Subsequent research added the basolateral amygdala, hippocampus, and vmPFC/dmPFC into this corticolimbic framework (**Allsop et al., 2018**; **Terranova et al., 2022**; **Huang et al., 2023**; **Silverstein et al., 2024**). In addition, neuromodulatory systems, including oxytocinergic, noradrenergic, and orexinergic signaling pathways, have emerged as important regulators of OBF (**Pisansky et al., 2017**; **Kim et al., 2025**; **Kim et al., 2026**). But the involvement of sensory processing in OBF has not been fully understood.

The ATm is the medial sector of the auditory thalamus (**LeDoux et al., 1990**; **Cai et al., 2019**). The ATm neurons control arousal brain state (**Y. Wang et al., 2023**), integrate socially relevant vocal cues to regulate adaptive social behavior (**Valtcheva et al., 2023**), and act as a central alarm system to gate multisensory innate threat cues to the amygdala (**Kang et al., 2022**). Our findings identify the ATm as a previously unrecognized component of the brain network for OBF. This discovery broadens the framework of OBF from a predominantly corticolimbic model to a sensory processing stage in which shared threat representations may begin to emerge before recruitment of amygdala-dependent fear circuits.

### *Adcyap1+* ATm neurons may act as sensory mirror neurons for OBF

Mirror neurons were first discovered in the monkey ventral premotor cortex, where individual neurons discharge during both action execution and observation of a corresponding action (**di Pellegrino et al., 1992**; **Rizzolatti et al., 1996**). Human neuroimaging subsequently implicated a broader frontoparietal mirror system encompassing the inferior frontal gyrus, ventral premotor cortex, and inferior parietal lobule (**Iacoboni et al., 1999**; **Rizzolatti and Craighero, 2004**). Recently, mirror-like neurons representing aggressive behaviors have been observed in the hypothalamus of mice, suggesting that neural representations shared between self and others also exist in subcortical circuits (**Yang et al., 2023**).

The concept of mirror neuron systems has been expanded from motor actions to emotions and sensations (**Keysers and Gazzola, 2009**). In the field of OBF research, emotional mirror-like neurons in the ACC were proposed to respond during both first-hand pain and observation of pain in conspecifics (**Carrillo et al., 2019**). Our findings place mirror-like threat processing at an earlier stage of the neural hierarchy. Notably, *Adcyap1*+ neurons in the ATm respond to both observational and self-experienced threats by integrating auditory, visual, and nociceptive inputs transmitted from brainstem regions. By relaying this information to the LA, these neurons may provide an upstream substrate for mirror-like representations in downstream corticolimbic circuits. Thus, shared representations of OBF and SEF may emerge at early stages of subcortical sensory processing rather than exclusively within cortical affective networks. We therefore term this population “sensory mirror neurons”.

### A double-edged role for PACAP signaling in OBF memory

Stress induces a series of molecular mechanisms that underlie fear memory in patients with PTSD (**Andero, 2025**). Among these, the PACAP–PAC1 receptor signaling shapes both adaptive and maladaptive activity within fear-related circuits (**Boucher et al., 2021**). In humans, the *ADCYAP1R1* variant rs2267735 is associated with increased risk of PTSD and greater symptom severity, particularly in females (**Ressler et al., 2011**). But how PACAP signaling is involved in stress-induced overgeneralized fear memory is not fully understood.

Our findings identify PACAP signaling in the ATm–LA pathway as a context-dependent regulator of OBF memory. Under physiological conditions, ATm-derived PACAP enhances LA neuronal excitability and supports the formation of OBF memory. Chronic stress shifts this mechanism toward maladaptive processing. Increased *Adcyap1* expression in ATm neurons is accompanied by enhanced PACAP signaling and prolonged LA activation, thereby weakening contextual discrimination and promoting fear generalization. Such inappropriate extension of fear beyond the original threat context is a key feature of trauma-related disorders, including PTSD (**Dunsmoor and Paz, 2015**; **Kaczkurkin et al., 2017**). PACAP signaling therefore functions as a double-edged neuromodulatory mechanism that facilitates adaptive social threat learning under physiological conditions but contributes to pathological fear generalization when amplified by chronic stress.

### Limitations of the study

This study has two principal limitations. <u>First</u>, although PACAP enhanced LA neuronal excitability, this study did not directly assess how PACAP release shapes synaptic transmission within the ATm–LA pathway. In future studies, slice electrophysiological experiments could help determine whether PACAP alters presynaptic glutamate release, postsynaptic responsiveness, or synaptic plasticity through PAC1 receptor signaling. <u>Second</u>, although we examined how PACAP–PAC1 receptor signaling is involved in fear memory formation and generalization, how it regulates extinction of fear memory remains unresolved. Resolving this question will fully clarify how *Adcyap1+* ATm neurons regulate adaptive social threat learning, stress-induced fear generalization, and relapse of fear memory, with potential relevance to trauma-related psychiatric disorders.

## Supporting information

Supplementary Table 1 Summary of cell counting strategies.

Supplementary Table 2 Summary of statistical analyses.

Supplementary Table 3 Summary of mouse lines and reagents.

Supplementary Video 1 OBF in wild-type mouse.

## Data availability

The data that support the findings of this study are available from the corresponding author upon request.

## Code availability

The MATLAB code for data analyses is available from the corresponding author upon request.

## ACKNOWLEDGEMENTS

This work was supported by the Brain Science and Brain-like Intelligence Technology-National Science and Technology Major Project (2021ZD0202701 to P.C.) and the New Cornerstone Science Foundation through the XPLORER PRIZE (P.C.). All data are archived in NIBS.

## AUTHOR CONTRIBUTIONS

Conceptualization, P.C., J.L., F.Z., Y.L., K.Y., Z.L., Q.L., S.S., and J.L.; investigation, X.G., D.G., Q.L., Y.L., Y.L., Z.C., H.W., H.G., and M.Z.; writing–original draft, P.C.; funding acquisition, P.C.; supervision, P.C.

## ETHICS APPROVAL

All animal experiments were conducted in accordance with protocols approved by the Administrative Panel on Laboratory Animal Care at the National Institute of Biological Sciences (NIBS), Beijing, China (NIBS2022M0028).

## ADDITIONAL INFORMATION

**Supplementary Table 1** Summary of cell counting strategies.

**Supplementary Table 2** Summary of statistical analyses.

**Supplementary Table 3** Summary of mouse lines and reagents.

**Supplementary Video 1** OBF in wild-type mouse, related to Fig. 1.

**Supplementary Video 2** Optogenetic activation of *Adcyap1+* ATm neurons evoked real-time place aversion (RTPA) behavior in an example mouse, related to Fig. 1.

**Supplementary Video 3** Optogenetic activation of *Cck+* MGB neurons did not evoke RTPA behavior in an example mouse, related to Fig. 1.

**Supplementary Video 4** Fiber photometry of *Adcyap1+* ATm neurons during footshock stimulation in an example mouse, related to Fig. 2.

**Supplementary Video 5** Fiber photometry of *Adcyap1+* ATm neurons during audiovisual presentation of the “horror movie” in an example mouse, related to Fig. 2.

**Supplementary Video 6** Fiber photometry of *Adcyap1+* ATm neurons during auditory-only presentation of the “horror movie” in an example mouse, related to Fig. 2.

**Supplementary Video 7** Fiber photometry of *Adcyap1+* ATm neurons during visual-only presentation of the “horror movie” in an example mouse, related to Fig. 2.

**Correspondence and requests for materials should be addressed to Dr. Peng Cao**

---

**Supplementary Fig. 1.**
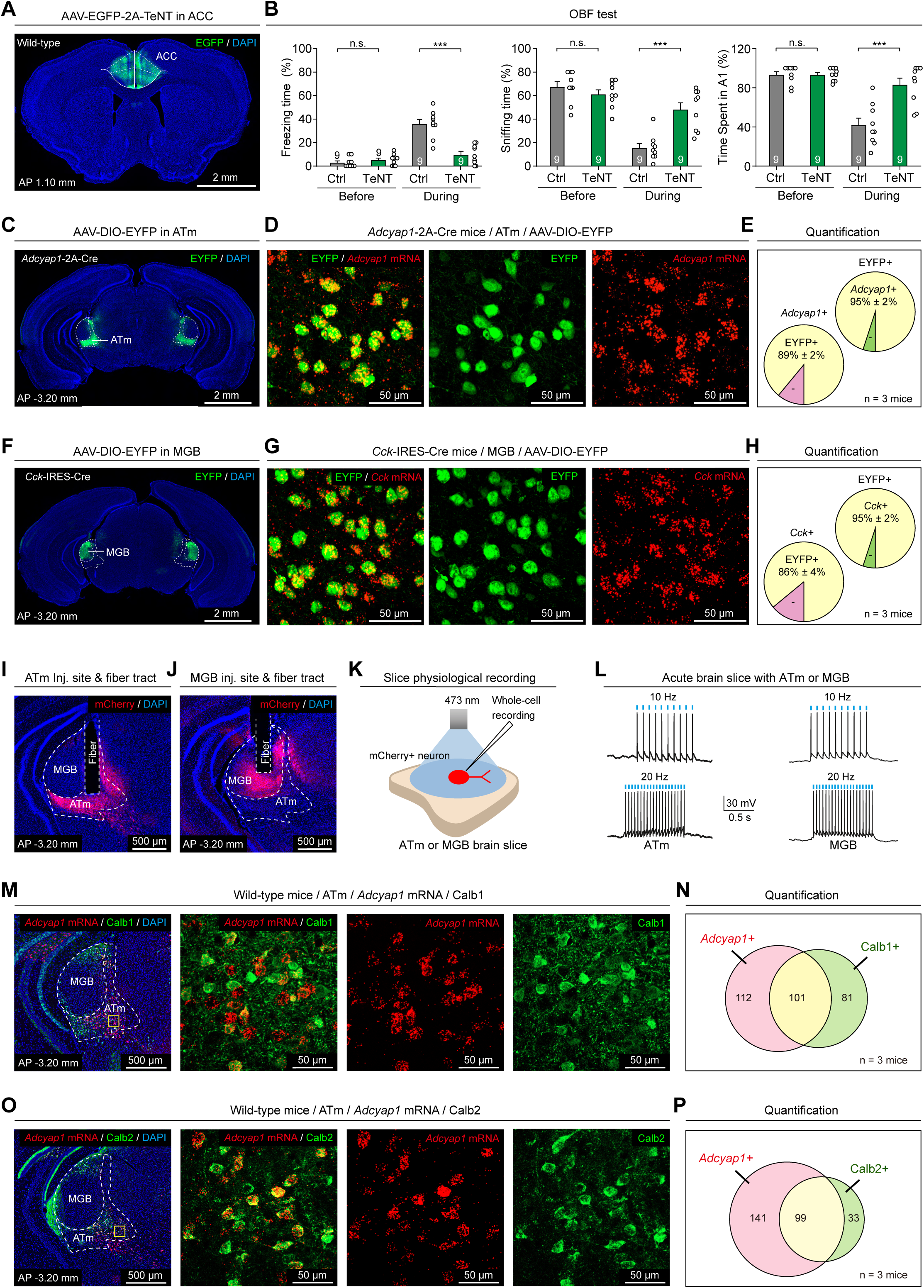
Characterization of *Adcyap1+* and *Cck+* neuronal populations in the auditory thalamus. **A** Representative coronal brain section showing expression of EGFP and TeNT in the ACC of wild-type mice. **B** Quantitative analyses showing the effects of synaptic inactivation of ACC neurons on freezing time (*left*), sniffing time (*middle*), and time in A1 (*right*) in “horror play” paradigm. **C, D** Representative coronal brain section (C) and higher-magnification images (D) showing EYFP-labeled *Adcyap1+* neurons in the ATm. **E** Quantification of specificity and efficiency for EYFP to label *Adcyap1*+ ATm neurons. **F, G** Representative coronal brain section (F) and higher-magnification images (G) showing EYFP-labeled *Cck+* neurons in the MGB. **H** Quantification of specificity and efficiency for EYFP to label *Cck*+ MGB neurons. **I, J** Representative coronal brain sections showing optical fiber tracks above ChR2-mCherry+ neurons in the ATm (I) and MGB (J). **K** Schematic diagram showing whole-cell recording of action potentials evoked by photostimulation of ChR2-mCherry+ neurons in acute brain slices. **L** Representative traces of phase-locked spiking activity evoked by light-pulse trains in ChR2-mCherry+ neurons in acute brain slices containing the ATm (*left*) or MGB (*right*). **M** Representative coronal brain section (*left*) and higher-magnification images (*right*) showing *Adcyap1* mRNA localization relative to Calb1+ neurons in the ATm of wild-type mice. **N** Quantification of partial overlap between *Adcyap1* mRNA and Calb1+ neurons in the ATm. **O** Representative coronal section (*left*) and higher-magnification images (*right*) showing *Adcyap1* mRNA localization relative to Calb2+ neurons in the ATm of wild-type mice. **P** Quantification of partial overlap between *Adcyap1* mRNA and Calb2+ neurons in the ATm. Scale bars and numbers of mice (B, E, H, N, and P) are indicated in corresponding panels. Data in (B, E and H) are presented as mean ± SEM. See also Supplementary Table 2.

**Supplementary Fig. 2.**
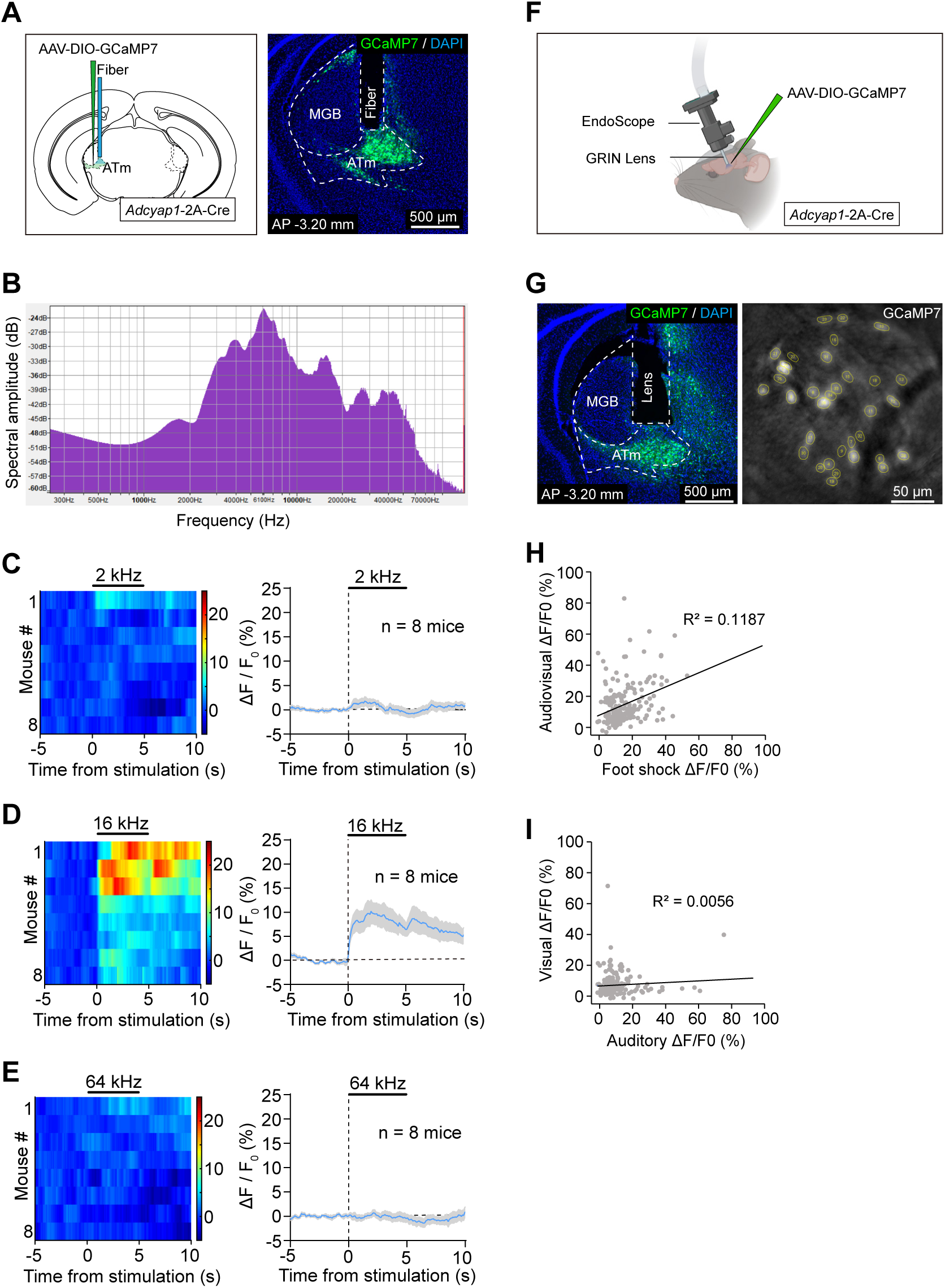
*Adcyap1+* ATm neurons preferentially respond to 16 kHz auditory stimuli. **A** Schematic diagram (*left*) and representative coronal brain section (*right*) showing the optical fiber track above GCaMP7-expressing *Adcyap1*+ ATm neurons of *Adcyap1*-2A-Cre mice. **B** Spectrum analysis of footshock-evoked mouse squeaks, showing energy distribution across different frequencies. **C–E** Heatmaps (*left*) and average GCaMP response traces (*right*) of *Adcyap1+* ATm neurons during presentation of 75 dB pure tones at 2 kHz (C), 16 kHz (D), and 64 kHz (E). **F, G** Schematic diagram (F) and representative micrographs (G) showing GRIN lens implantation and endoscope imaging of GCaMP-expressing ATm neurons. **H** Scatter plot showing weak correlation between neuronal responses to foot-shock and audiovisual stimulation in individual neurons. **I** Scatter plot showing weak correlation between neuronal responses to auditory-only and visual-only stimuli in individual neurons. Scale bars and numbers of mice (C–E) are indicated in corresponding panels. Data in (C–E) are presented as mean ± SEM.

**Supplementary Fig. 3.**
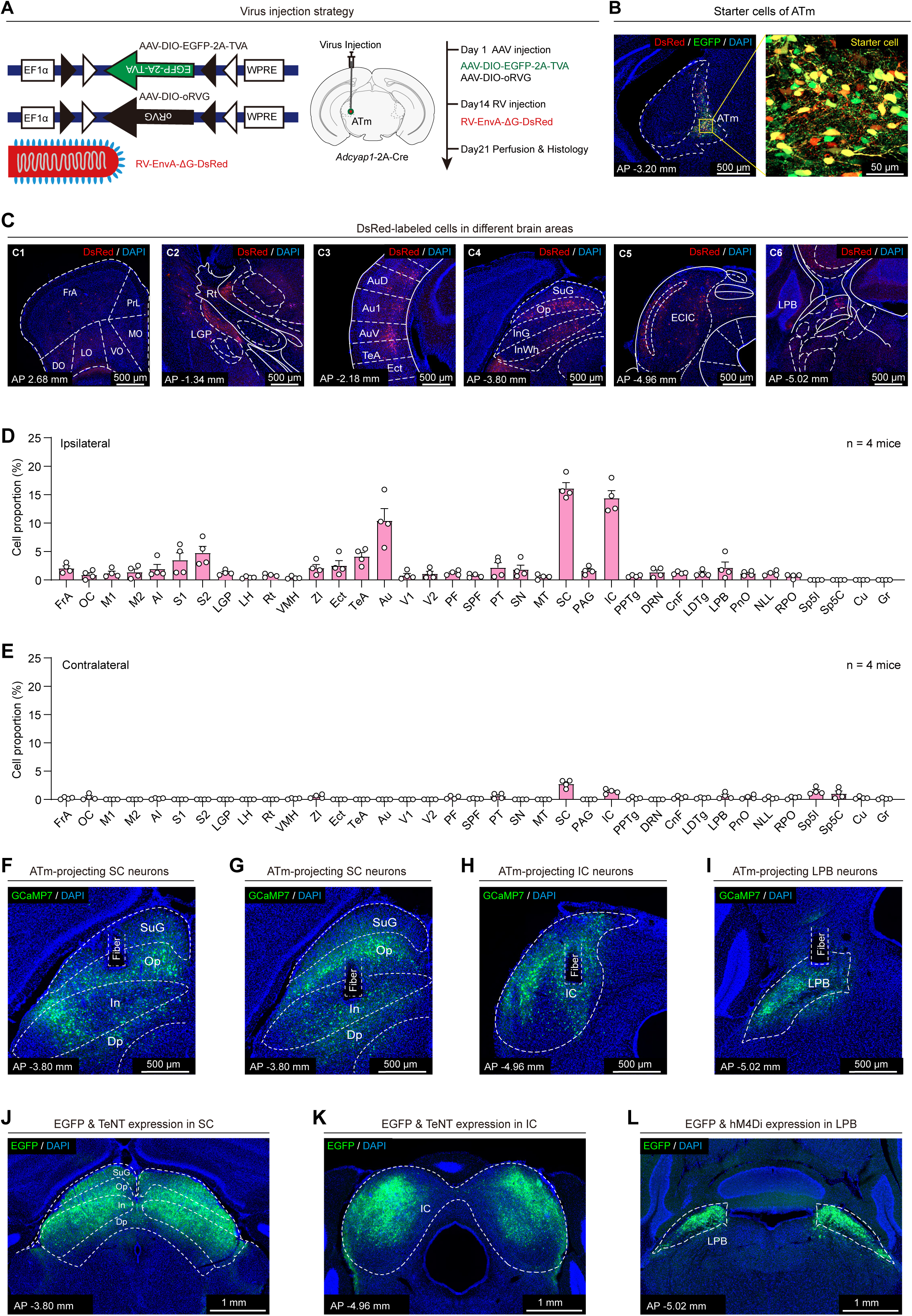
Mapping monosynaptic inputs to *Adcyap1+* ATm neurons. **A** Schematic diagram (*left*) and timeline (*right*) showing injection of two helper AAV vectors followed by RV into the ATm of *Adcyap1*-2A-Cre mice for monosynaptic input mapping. **B** Representative coronal brain section (*left*) and higher-magnification image (*right*) showing starter neurons in the ATm of *Adcyap1*-2A-Cre mice. **C** Representative coronal sections showing the distribution of RV-labeled DsRed+ cells in multiple brain regions. **D, E** Quantification of the proportions of RV-labeled DsRed+ input neurons in selected ipsilateral (D) and contralateral (E) brain regions that monosynaptically project to *Adcyap1+* ATm neurons. **F–I** Representative coronal brain sections showing optical fiber tracks above GCaMP-expressing neurons in the optic nerve layer (Op) of the SC (F), intermediate layers (In) of the SC (G), IC (H), and LPB (I) of wild-type mice. **J–L** Representative coronal brain sections showing bilateral AAV injection sites in the SC (J), IC (K), and LPB (L) of wild-type mice. For (D and E), cell counts in each region were normalized to the total number of DsRed+ cells across all the quantified regions. Scale bars and numbers of mice (D and E) are indicated in corresponding panels. Data in (D and E) are presented as mean ± SEM. See also Supplementary Table 1.

**Supplementary Fig. 4.**
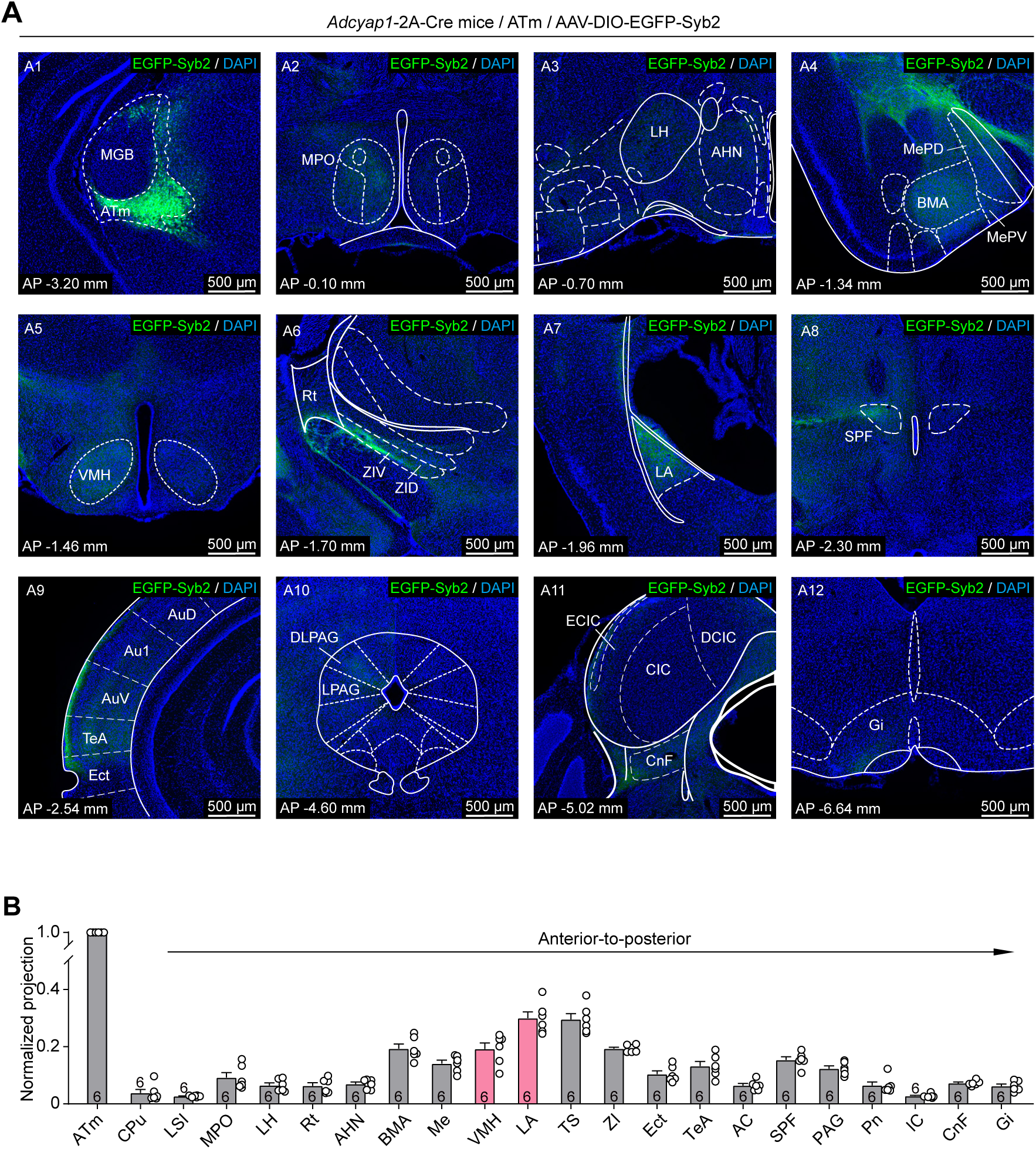
Mapping efferent pathways from *Adcyap1+* ATm neurons. **A** Representative coronal brain sections showing EGFP-Syb2-labeled *Adcyap1+* neurons in the ATm of *Adcyap1*-2A-Cre mice (A1) and EGFP-Syb2-labeled axonal projections from *Adcyap1+* ATm neurons across multiple brain regions (A2–A12). **B** Quantification of EGFP-Syb2-labeled axonal projections from *Adcyap1+* ATm neurons across multiple brain regions. Numbers of mice (B) are indicated in corresponding panels. Data in (B) are presented as mean ± SEM. See also Supplementary Table 1.

**Supplementary Fig. 5.**
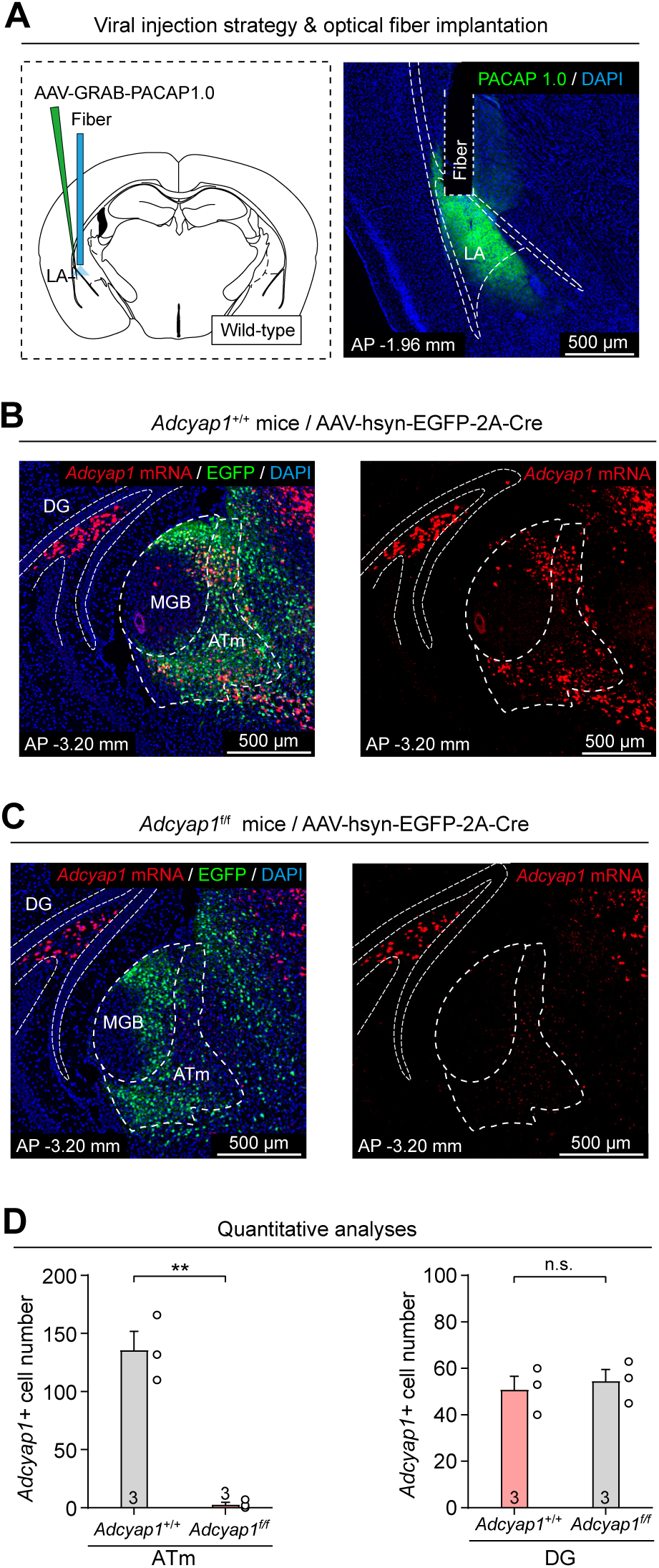
PACAP release in LA and its function in OBF memory formation. **A** Schematic diagram (left) and example coronal brain section (right) showing fiber photometry recording of GRAB-PACAP fluorescence in LA neurons. **B** Representative coronal brain sections showing *Adcyap1* mRNA expression in EGFP+ cells of *Adcyap1*^+/+^ mice. **C** Representative coronal sections showing loss of *Adcyap1* mRNA signal in EGFP+ cells of *Adcyap1^f/f^* mice. **D** Quantification of numbers of *Adcyap1+* cells in the ATm (*left*) and dentate gyrus (DG; *right*) in control mice and mice with ATm-specific *Adcyap1* deletion. Scale bars and numbers of mice (D) are indicated in corresponding panels. Data in (D) are presented as mean ± SEM. Statistical comparisons in (D) were performed using Student’s *t*-test (\*\**P* < 0.01, n.s. *P* > 0.05). See also Supplementary Table 2.

**Supplementary Fig. 6.**
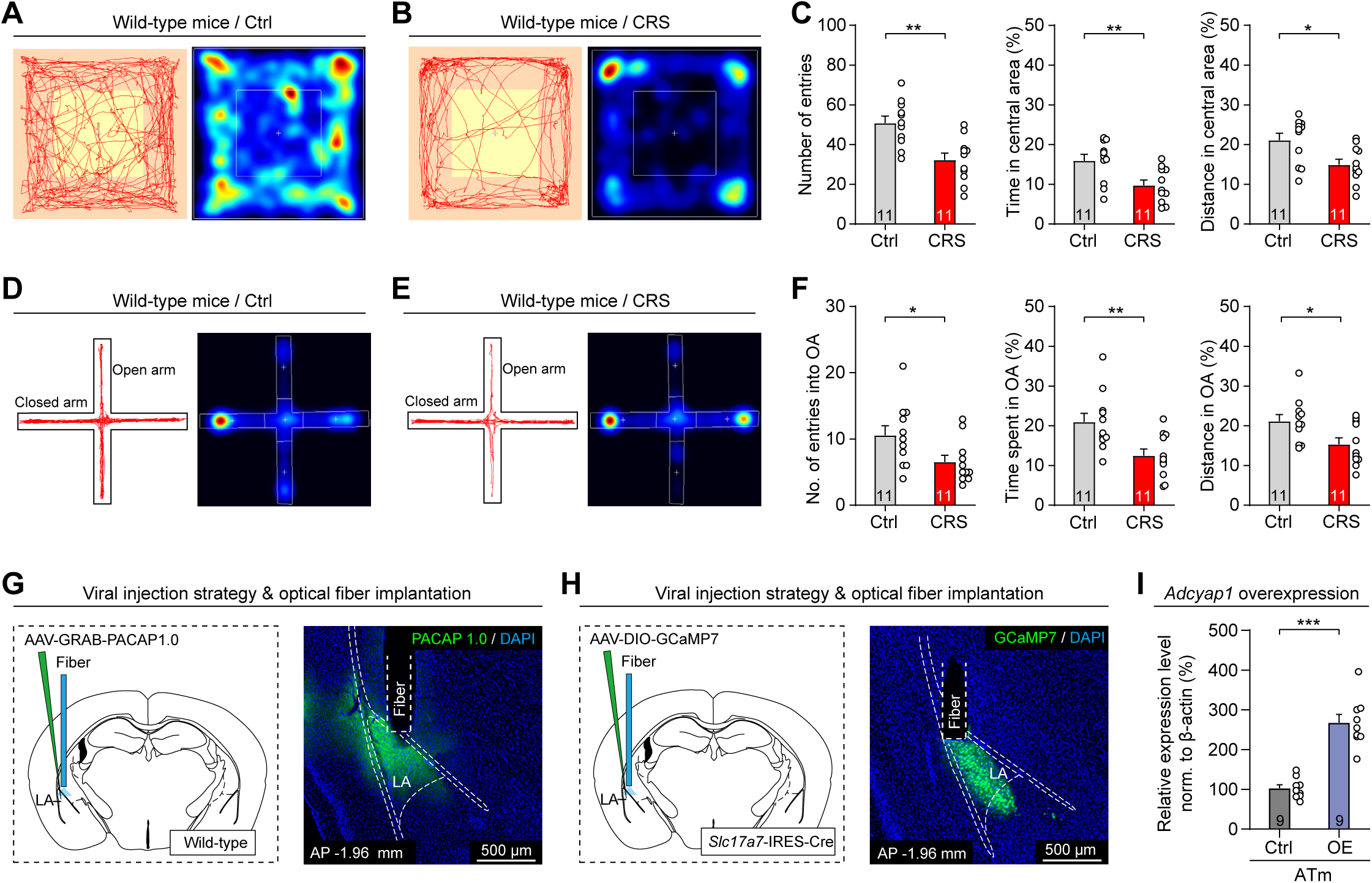
CRS-induced anxiety-like behaviors. **A, B** Representative locomotor trajectories (*left*) and occupancy heatmaps (*right*) of a control (A) and CRS mouse (B) in the open-field test. **C** Quantification of entries into the center zone (*left*), time spent in the center area (*middle*), and distance traveled in the central area (*right*) in control and CRS mice. **D, E** Representative locomotor trajectories (*left*) and occupancy heatmaps (*right*) of a control (D) and CRS mouse (E) in the elevated plus-maze test. **F** Quantification of entries into the open arms (*left*), time spent in the open arms (*middle*), and distance traveled in the open arms (*right*) in control and CRS mice. **G** Schematic diagram (*left*) and representative coronal brain section (*right*) showing the optical fiber track above GRAB-PACAP1.0-expressing neurons in the LA of wild-type mice. **H** Schematic diagram (*left*) and representative coronal brain section (*right*) showing the optical fiber track above GCaMP-expressing neurons in the LA of *Slc17a7*-IRES-Cre mice. **I** Quantitative analyses of *Adcyap1* mRNA level, showing overexpression of *Adcyap1* in ATm. Scale bars and numbers of mice (C, F and I) are indicated in corresponding panels. Data in (C, F and I) are presented as mean ± SEM. Statistical comparisons in (C, F and I) were performed using Student’s *t*-test (\**P* < 0.05, \*\**P* < 0.01, \*\*\**P* < 0.001). See also Supplementary Table 2.

## REFERENCES

1. Decety J, Jackson PL. The functional architecture of human empathy. Behav Cogn Neurosci Rev. 2004;3:71–100. 10.1177/1534582304267187

2. Singer T, Lamm C. The social neuroscience of empathy. Ann N Y Acad Sci. 2009;1156:81–96. 10.1111/j.1749-6632.2009.04418.x

3. Zaki J, Ochsner KN. The neuroscience of empathy: progress, pitfalls and promise. Nat Neurosci. 2012;15:675–80. 10.1038/nn.3085

4. de Waal FBM, Preston SD. Mammalian empathy: behavioural manifestations and neural basis. Nat Rev Neurosci. 2017;18:498–509. 10.1038/nrn.2017.72

5. Debiec J, Olsson A. Social fear learning: from animal models to human function. Trends Cogn Sci. 2017;21:546–55. 10.1016/j.tics.2017.04.010

6. Kim A, Keum S, Shin H. Observational fear behavior in rodents as a model for empathy. Genes Brain Behav. 2019;18:e12521. 10.1111/gbb.12521

7. Wesarg-Menzel C, Gallistl M, Niconchuk M, Engert V. Adding to the burden: the tendency to resonate with others’ stress is linked to higher PTSD symptom severity in individuals with war-related trauma. Transl Psychiatry. 2025;15:331. 10.1038/s41398-025-03548-4

8. Keum S, Shin H-S. Neural basis of observational fear learning: a potential model of affective empathy. Neuron. 2019;104:78–86. 10.1016/j.neuron.2019.09.013

9. Keysers C, Gazzola V. Vicarious emotions of fear and pain in rodents. Affect Sci. 2023;4:662–71. 10.1007/s42761-023-00198-x

10. Jeon D, Kim S, Chetana M, Jo D, Ruley HE, Lin S-Y, et al. Observational fear learning involves affective pain system and Cav1.2 Ca^2+^ channels in ACC. Nat Neurosci. 2010;13:482–8. 10.1038/nn.2504

11. Carrillo M, Han Y, Migliorati F, Liu M, Gazzola V, Keysers C. Emotional mirror neurons in the rat’s anterior cingulate cortex. Curr Biol. 2019;29:1301–12.e6. 10.1016/j.cub.2019.03.024

12. Choi J, Lee Y-B, So D, Kim JY, Choi S, Kim S, et al. Cortical representations of affective pain shape empathic fear in male mice. Nat Commun. 2025;16:1937. 10.1038/s41467-025-57230-w

13. Allsop SA, Wichmann R, Mills F, Burgos-Robles A, Chang C-J, Felix-Ortiz AC, et al. Corticoamygdala transfer of socially derived information gates observational learning. Cell. 2018;173:1329–42.e18. 10.1016/j.cell.2018.04.004

14. Huang Z, Chung M, Tao K, Watarai A, Wang M-Y, Ito H, et al. Ventromedial prefrontal neurons represent self-states shaped by vicarious fear in male mice. Nat Commun. 2023;14:3458. 10.1038/s41467-023-39081-5

15. Silverstein SE, O’Sullivan R, Bukalo O, Pati D, Schaffer JA, Limoges A, et al. A distinct cortical code for socially learned threat. Nature. 2024;626:1066–72. 10.1038/s41586-023-07008-1

16. Terranova JI, Yokose J, Osanai H, Marks WD, Yamamoto J, Ogawa SK, et al. Hippocampal-amygdala memory circuits govern experience-dependent observational fear. Neuron. 2022;110:1416–31.e13. 10.1016/j.neuron.2022.01.019

17. Peng S, Yang X, Meng S, Liu F, Lv Y, Yang H, et al. Dual circuits originating from the ventral hippocampus independently facilitate affective empathy. Cell Rep. 2024;43:114277. 10.1016/j.celrep.2024.114277

18. Morrison I, Lloyd D, Di Pellegrino G, Roberts N. Vicarious responses to pain in anterior cingulate cortex: is empathy a multisensory issue? Cogn Affect Behav Neurosci. 2004;4:270–8. 10.3758/cabn.4.2.270

19. Xie Z, Gu H, Huang M, Cheng X, Shang C, Tao T, et al. Mechanically evoked defensive attack is controlled by GABAergic neurons in the anterior hypothalamic nucleus. Nat Neurosci. 2022;25:72–85. 10.1038/s41593-021-00985-4

20. Gunaydin LA, Grosenick L, Finkelstein JC, Kauvar IV, Fenno LE, Adhikari A, et al. Natural neural projection dynamics underlying social behavior. Cell. 2014;157:1535–51. 10.1016/j.cell.2014.05.017

21. Dana H, Sun Y, Mohar B, Hulse BK, Kerlin AM, Hasseman JP, et al. High-performance calcium sensors for imaging activity in neuronal populations and microcompartments. Nat Methods. 2019;16:649–57. 10.1038/s41592-019-0435-6

22. Zhao M, Zhang L, Chen Z, Zhang S, Cheng X, Huang M, et al. A molecularly defined brain circuit module for regulating panic-like defensive state. Nat Commun. 2025;16:5523. 10.1038/s41467-025-60529-3

23. Wickersham IR, Finke S, Conzelmann K-K, Callaway EM. Retrograde neuronal tracing with a deletion-mutant rabies virus. Nat Methods. 2007;4:47–9. 10.1038/nmeth999

24. Liu Z, Chen Z, Shang C, Yan F, Shi Y, Zhang J, et al. IGF1-dependent synaptic plasticity of mitral cells in olfactory memory during social learning. Neuron. 2017;95:106–22.e5. 10.1016/j.neuron.2017.06.015

25. Chen J, Cheng M, Wang L, Zhang L, Xu D, Cao P, et al. A vagal-NTS neural pathway that stimulates feeding. Curr Biol. 2020;30:3986–98.e5. 10.1016/j.cub.2020.07.084

26. Fuccillo MV, Földy C, Gökce Ö, Rothwell PE, Sun GL, Malenka RC, et al. Single-cell mRNA profiling reveals cell-type-specific expression of neurexin isoforms. Neuron. 2015;87:326–40. 10.1016/j.neuron.2015.06.028

27. Livak KJ, Schmittgen TD. Analysis of relative gene expression data using real-time quantitative PCR and the 2−ΔΔC(T) method. Methods. 2001;25:402–8. 10.1006/meth.2001.1262

28. Xu W, Südhof TC. A neural circuit for memory specificity and generalization. Science. 2013;339:1290–5. 10.1126/science.1229534

29. Shang C, Chen Z, Liu A, Li Y, Zhang J, Qu B, et al. Divergent midbrain circuits orchestrate escape and freezing responses to looming stimuli in mice. Nat Commun. 2018;9:1232. 10.1038/s41467-018-03580-7

30. Wang Y, You L, Tan K, Li M, Zou J, Zhao Z, et al. A common thalamic hub for general and defensive arousal control. Neuron. 2023;111:3270–87.e8. 10.1016/j.neuron.2023.07.007

31. Cai D, Yue Y, Su X, Liu M, Wang Y, You L, et al. Distinct anatomical connectivity patterns differentiate subdivisions of the nonlemniscal auditory thalamus in mice. Cereb Cortex. 2019;29:2437–54. 10.1093/cercor/bhy115

32. Barsy B, Kocsis K, Magyar A, Babiczky Á, Szabó M, Veres JM, et al. Associative and plastic thalamic signaling to the lateral amygdala controls fear behavior. Nat Neurosci. 2020;23:625–37. 10.1038/s41593-020-0620-z

33. Ghosh KK, Burns LD, Cocker ED, Nimmerjahn A, Ziv Y, El Gamal A, et al. Miniaturized integration of a fluorescence microscope. Nat Methods. 2011;8:871–8. 10.1038/nmeth.1694

34. Goldberg ME, Wurtz RH. Activity of superior colliculus in behaving monkey. I. Visual receptive fields of single neurons. J Neurophysiol. 1972;35:542–59. 10.1152/jn.1972.35.4.542

35. Liu X, Huang H, Snutch TP, Cao P, Wang L, Wang F. The superior colliculus: cell types, connectivity, and behavior. Neurosci Bull. 2022;38:1519–40. 10.1007/s12264-022-00858-1

36. Morest DK, Oliver DL. The neuronal architecture of the inferior colliculus in the cat: defining the functional anatomy of the auditory midbrain. J Comp Neurol. 1984;222:209–36. 10.1002/cne.902220206

37. Casseday JH, Fremouw T, Covey E. The inferior colliculus: a hub for the central auditory system. In: Oertel D, Fay RR, Popper AN (eds). Integrative Functions in the Mammalian Auditory Pathway. Springer: New York, 2002, pp 238–318. 10.1007/978-1-4757-3654-0_7

38. Cechetto DF, Standaert DG, Saper CB. Spinal and trigeminal dorsal horn projections to the parabrachial nucleus in the rat. J Comp Neurol. 1985;240:153–60. 10.1002/cne.902400205

39. Chiang MC, Bowen A, Schier LA, Tupone D, Uddin O, Heinricher MM. Parabrachial complex: a hub for pain and aversion. J Neurosci. 2019;39:8225–30. 10.1523/JNEUROSCI.1162-19.2019

40. Meredith MA, Stein BE. Visual, auditory, and somatosensory convergence on cells in superior colliculus results in multisensory integration. J Neurophysiol. 1986;56:640–62. 10.1152/jn.1986.56.3.640

41. Aitkin LM, Dickhaus H, Schult W, Zimmermann M. External nucleus of inferior colliculus: auditory and spinal somatosensory afferents and their interactions. J Neurophysiol. 1978;41:837–47. 10.1152/jn.1978.41.4.837

42. Rogan MT, Stäubli UV, LeDoux JE. Fear conditioning induces associative long-term potentiation in the amygdala. Nature. 1997;390:604–7. 10.1038/37601

43. Johansen JP, Cain CK, Ostroff LE, LeDoux JE. Molecular mechanisms of fear learning and memory. Cell. 2011;147:509–24. 10.1016/j.cell.2011.10.034

44. Canteras NS. The medial hypothalamic defensive system: hodological organization and functional implications. Pharmacol Biochem Behav. 2002;71:481–91. 10.1016/s0091-3057(01)00685-2

45. Wang L, Chen IZ, Lin D. Collateral pathways from the ventromedial hypothalamus mediate defensive behaviors. Neuron. 2015;85:1344–58. 10.1016/j.neuron.2014.12.025

46. Zingg B, Chou XL, Zhang ZG, Mesik L, Liang F, Tao HW, et al. AAV-mediated anterograde transsynaptic tagging: mapping corticocollicular input-defined neural pathways for defense behaviors. Neuron. 2017;93:33–47. 10.1016/j.neuron.2016.11.045

47. Wang H, Qian T, Zhao Y, Zhuo Y, Wu C, Osakada T, et al. A tool kit of highly selective and sensitive genetically encoded neuropeptide sensors. Science. 2023;382:eabq8173. 10.1126/science.abq8173

48. Ressler KJ, Mercer KB, Bradley B, Jovanovic T, Mahan A, Kerley K, et al. Post-traumatic stress disorder is associated with PACAP and the PAC1 receptor. Nature. 2011;470:492–7. 10.1038/nature09856

49. Pisansky MT, Hanson LR, Gottesman II, Gewirtz JC. Oxytocin enhances observational fear in mice. Nat Commun. 2017;8:2102. 10.1038/s41467-017-02279-5

50. Kim J-H, Choi D-E, Shin H-S. The lateralized LC-NAergic system distinguishes vicarious versus direct fear in mice. Nat Commun. 2025;16:2364. 10.1038/s41467-025-57701-0

51. Kim JG, Cron GO, Kim M, Hossain A, Lee JH. Empathy and prosocial behavior powered by orexin-driven theta oscillations. Science. 2026;391:800–6. 10.1126/science.aea7140

52. LeDoux J, Farb C, Ruggiero D. Topographic organization of neurons in the acoustic thalamus that project to the amygdala. J Neurosci. 1990;10:1043–54. 10.1523/JNEUROSCI.10-04-01043.1990

53. Valtcheva S, Issa HA, Bair-Marshall CJ, Martin KA, Jung K, Zhang Y, et al. Neural circuitry for maternal oxytocin release induced by infant cries. Nature. 2023;621:788–95. 10.1038/s41586-023-06540-4

54. Kang SJ, Liu S, Ye M, Kim D-I, Pao GM, Copits BA, et al. A central alarm system that gates multi-sensory innate threat cues to the amygdala. Cell Rep. 2022;40:111222. 10.1016/j.celrep.2022.111222

55. di Pellegrino G, Fadiga L, Fogassi L, Gallese V, Rizzolatti G. Understanding motor events: a neurophysiological study. Exp Brain Res. 1992;91:176–80. 10.1007/BF00230027

56. Rizzolatti G, Fadiga L, Gallese V, Fogassi L. Premotor cortex and the recognition of motor actions. Brain Res Cogn Brain Res. 1996;3:131–41. 10.1016/0926-6410(95)00038-0

57. Iacoboni M, Woods RP, Brass M, Bekkering H, Mazziotta JC, Rizzolatti G. Cortical mechanisms of human imitation. Science. 1999;286:2526–8. 10.1126/science.286.5449.2526

58. Rizzolatti G, Craighero L. The mirror-neuron system. Annu Rev Neurosci. 2004;27:169–92. 10.1146/annurev.neuro.27.070203.144230

59. Yang T, Bayless DW, Wei Y, Landayan D, Marcelo IM, Wang Y, et al. Hypothalamic neurons that mirror aggression. Cell. 2023;186:1195–211.e19. 10.1016/j.cell.2023.01.022

60. Keysers C, Gazzola V. Expanding the mirror: vicarious activity for actions, emotions, and sensations. Curr Opin Neurobiol. 2009;19:666–71. 10.1016/j.conb.2009.10.006

61. Andero R. Stress-induced changes in the molecular processes underlying fear memories: implications for PTSD and relevant animal models. Mol Psychiatry. 2025; 30: 2219–2227. 10.1038/s41380-025-02910-8

62. Boucher MN, May V, Braas KM, Hammack SE. PACAP orchestration of stress-related responses in neural circuits. Peptides. 2021;142:170554. 10.1016/j.peptides.2021.170554

63. Dunsmoor JE, Paz R. Fear generalization and anxiety: behavioral and neural mechanisms. Biol Psychiatry. 2015;78:336–43. 10.1016/j.biopsych.2015.04.010

64. Kaczkurkin AN, Burton PC, Chazin SM, Manbeck AB, Espensen-Sturges T, Cooper SE, et al. Neural substrates of overgeneralized conditioned fear in PTSD. Am J Psychiatry. 2017;174:125–34. 10.1176/appi.ajp.2016.15121549

