## Supplementary Table 1 Summary of cell counting strategies. for "Multisensory integration in thalamoamygdala pathway for fear representation shared between self and others"

| Brain region | Section Type | Section Range (mm) | Total collection | Sampling |
| --- | --- | --- | --- | --- |
| ACC | Coronal section (40 μm) | Bregma (+2.3 to -0.8) | Approximately 78 sections | To sample all the sections |
| ATm | Coronal section (40 μm) | Bregma (-2.7 to -3.5) | Approximately 20 sections | To sample all the sections |
| MGB | Coronal section (40 μm) | Bregma (-2.8 to -3.8) | Approximately 25 sections | To sample all the sections |
| LA | Coronal section (40 μm) | Bregma (-0.9 to -2.5) | Approximately 40 sections | To sample all the sections |
| SC | Coronal section (40 μm) | Bregma (-2.8 to -4.8) | Approximately 50 sections | To sample all the sections |
| IC | Coronal section (40 μm) | Bregma (-4.0 to -5.5) | Approximately 38 sections | To sample all the sections |
| LPB | Coronal section (40 μm) | Bregma (-5.0 to -5.7) | Approximately 18 sections | To sample all the sections |
| VMH | Coronal section (40 μm) | Bregma (-1.0 to -2.1) | Approximately 28 sections | To sample all the sections |
| TS | Coronal section (40 μm) | Bregma (-1.1 to -2.3) | Approximately 30 sections | To sample all the sections |
| CPu | Coronal section (40 μm) | Bregma (+1.9 to -1.0) | Approximately 72 sections | To sample all the sections |
| LSI | Coronal section (40 μm) | Bregma (+1.7 to -0.2) | Approximately 48 sections | To sample all the sections |
| MPO | Coronal section (40 μm) | Bregma (+0.2 to -0.6) | Approximately 20 sections | To sample all the sections |
| AHN | Coronal section (40 μm) | Bregma (-0.3 to -1.3) | Approximately 25 sections | To sample all the sections |
| LH | Coronal section (40 μm) | Bregma (-0.3 to -2.5) | Approximately 55 sections | To sample all the sections |
| Rt | Coronal section (40 μm) | Bregma (-0.4 to -2.2) | Approximately 45 sections | To sample all the sections |
| ZI | Coronal section (40 μm) | Bregma (-0.9 to -3.2) | Approximately 58 sections | To sample all the sections |
| BMA | Coronal section (40 μm) | Bregma (-0.6 to -2.9) | Approximately 58 sections | To sample all the sections |
| Me | Coronal section (40 μm) | Bregma (-0.7 to -2.2) | Approximately 38 sections | To sample all the sections |
| Ect | Coronal section (40 μm) | Bregma (-1.3 to -5.2) | Approximately 98 sections | To sample all the sections |
| TeA | Coronal section (40 μm) | Bregma (-1.8 to -4.9) | Approximately 78 sections | To sample all the sections |
| AC | Coronal section (40 μm) | Bregma (-1.7 to -3.8) | Approximately 52 sections | To sample all the sections |
| SPF | Coronal section (40 μm) | Bregma (-2.0 to -3.1) | Approximately 28 sections | To sample all the sections |
| PAG | Coronal section (40 μm) | Bregma (-2.9 to -5.2) | Approximately 58 sections | To sample all the sections |
| PnO | Coronal section (40 μm) | Bregma (-3.8 to -5.7) | Approximately 48 sections | To sample all the sections |
| CnF | Coronal section (40 μm) | Bregma (-4.1 to -5.2) | Approximately 28 sections | To sample all the sections |
| Gi | Coronal section (40 μm) | Bregma (-5.5 to -7.1) | Approximately 40 sections | To sample all the sections |
| FrA | Coronal section (40 μm) | Bregma (+3.2 to +2.6) | Approximately 15 sections | To sample all the sections |
| OC | Coronal section (40 μm) | Bregma (+3.2 to +1.8) | Approximately 35 sections | To sample all the sections |
| M1 | Coronal section (40 μm) | Bregma (+2.4 to -1.4) | Approximately 95 sections | To sample all the sections |
| M2 | Coronal section (40 μm) | Bregma (+2.5 to -1.4) | Approximately 98 sections | To sample all the sections |
| AI | Coronal section (40 μm) | Bregma (+2.5 to -1.3) | Approximately 95 sections | To sample all the sections |
| S1 | Coronal section (40 μm) | Bregma (+2.0 to -2.5) | Approximately 113 sections | To sample all the sections |
| S2 | Coronal section (40 μm) | Bregma (+1.2 to -1.8) | Approximately 75 sections | To sample all the sections |
| LGP | Coronal section (40 μm) | Bregma (+0.0 to -1.7) | Approximately 43 sections | To sample all the sections |
| V1 | Coronal section (40 μm) | Bregma (-2.1 to -5.2) | Approximately 78 sections | To sample all the sections |
| V2 | Coronal section (40 μm) | Bregma (-2.1 to -5.0) | Approximately 73 sections | To sample all the sections |
| PF | Coronal section (40 μm) | Bregma (-2.0 to -2.8) | Approximately 20 sections | To sample all the sections |
| PT | Coronal section (40 μm) | Bregma (-2.2 to -3.4) | Approximately 30 sections | To sample all the sections |
| SN | Coronal section (40 μm) | Bregma (-2.4 to -4.0) | Approximately 40 sections | To sample all the sections |
| MT | Coronal section (40 μm) | Bregma (-2.9 to -3.4) | Approximately 13 sections | To sample all the sections |

| | | | | |
|---|---|---|---|---|
| PPTg | Coronal section (40 μm) | Bregma (-4.0 to -5.0) | Approximately 25 sections | To sample all the sections |
| DRN | Coronal section (40 μm) | Bregma (-4.2 to -5.3) | Approximately 28 sections | To sample all the sections |
| LDTg | Coronal section (40 μm) | Bregma (-4.8 to -5.8) | Approximately 25 sections | To sample all the sections |
| NLL | Coronal section (40 μm) | Bregma (-4.1 to -5.0) | Approximately 23 sections | To sample all the sections |
| RPO | Coronal section (40 μm) | Bregma (-5.3 to -7.8) | Approximately 63 sections | To sample all the sections |
| Sp5I | Coronal section (40 μm) | Bregma (-6.1 to -7.7) | Approximately 40 sections | To sample all the sections |
| Sp5C | Coronal section (40 μm) | Bregma (-7.5 to -8.3) | Approximately 20 sections | To sample all the sections |
| Cu | Coronal section (40 μm) | Bregma (-6.7 to -8.3) | Approximately 40 sections | To sample all the sections |
| Gr | Coronal section (40 μm) | Bregma (-7.6 to -8.3) | Approximately 18 sections | To sample all the sections |
| DG | Coronal section (40 μm) | Bregma (-0.9 to -4.2) | Approximately 83 sections | To sample all the sections |
