## Supplementary Table 2 Summary of statistical analyses. for "Multisensory integration in thalamoamygdala pathway for fear representation shared between self and others"

| Figure | Sample size (n) | Statistical test | *P* values |
| --- | --- | --- | --- |
| Fig. 1C | Before = 5 mice<br>During = 5 mice | Student's t-test | Freezing time: Before vs. During: $P$= 0.0017 **<br>Sniffing time: Before vs. During: $P$= 0.0009 ***<br>Time spent in A1: Before vs. During: $P$= 0.0006 *** |
| Fig. 1E | Baseline = 9 mice<br>Auditory = 9 mice<br>Visual = 9 mice<br>Auditory + visual = 9 mice | Student's t-test | Auditory vs. Auditory + visual: $P$= 0.0435 *<br>Visual vs. Auditory + visual: $P$= 0.0456 * |
| Fig. 1F | Baseline = 9 mice<br>Auditory = 9 mice<br>Visual = 9 mice<br>Auditory + visual = 9 mice | Student's t-test | Auditory vs. Auditory + visual: $P$= 0.0190 *<br>Visual vs. Auditory + visual: $P$= 0.0513 n.s. |
| Fig. 1G | Baseline = 9 mice<br>Auditory = 9 mice<br>Visual = 9 mice<br>Auditory + visual = 9 mice | Student's t-test | Auditory vs. Auditory + visual: $P$= 0.0263 *<br>Visual vs. Auditory + visual: $P$= 0.0096 ** |
| Fig. 1I | Ctrl = 3 mice<br>OBF = 3 mice | Student's t-test | ATm *Fos+* cells: Ctrl vs. OBF: $P$= 0.0007 ***<br>MGB *Fos+* cells: Ctrl vs. OBF: $P$= 0.0010 ** |
| Fig. 1N | Ctrl = 11 mice<br>TeNT = 12 mice | Student's t-test | Freezing time: Ctrl vs. TeNT: $P$= 3.8735E-5 ***<br>Sniffing time: Ctrl vs. TeNT: $P$= 2.5358E-6 ***<br>Time spent in A1: Ctrl vs. TeNT: $P$= 1.5708E-11 *** |
| Fig. 1O | Ctrl = 9 mice<br>TeNT = 9 mice | Student's t-test | Ctrl vs. TeNT: $P$= 0.0019 ** |
| Fig. 1Q | Ctrl = 9 mice<br>TeNT = 9 mice | Student's t-test | Freezing time: Ctrl vs. TeNT: $P$= 0.3886 n.s.<br>Sniffing time: Ctrl vs. TeNT: $P$= 0.3269 n.s.<br>Time spent in A1: Ctrl vs. TeNT: $P$= 0.2520 n.s. |
| Fig. 1R | Ctrl = 9 mice<br>TeNT = 9 mice | Student's t-test | Ctrl vs. TeNT: $P$= 0.8825 n.s. |
| Fig. 1T | Pre = 9 mice<br>Post = 9 mice | Student's t-test | Pre vs. Post: $P$= 1.8277E-9 *** |
| Fig. 1V | Pre = 9 mice<br>Post = 9 mice | Student's t-test | Pre vs. Post: $P$= 0.5031 n.s. |
| Fig. 2O | 4 kHz = 8 mice<br>16 kHz = 8 mice | Student's t-test | Freezing time: 4 kHz-Before vs. 16 kHz-Before: $P$= 0.7438 n.s.<br>4 kHz-During vs. 16 kHz-During: $P$= 2.2876E-4 ***<br>Sniffing time: 4 kHz-Before vs. 16 kHz-Before: $P$= 0.9637 n.s.<br>4 kHz-During vs. 16 kHz-During: $P$= 1.7307E-7 ***<br>Time spent in A1: 4 kHz-Before vs. 16 kHz-Before: $P$= 0.2379 n.s.<br>4 kHz-During vs. 16 kHz-During: $P$= 3.6822E-9 *** |
| Fig. 2S | Both = 6 mice<br>Footshock = 6 mice<br>Audiovisual stimuli = 6 mice<br>None = 6 mice | Student's t-test | Both vs. Footshock: $P$= 9.8150E-7 ***<br>Both vs. Audiovisual stimuli: $P$= 1.6755E-7 ***<br>Both vs. None: $P$= 3.4985E-8 *** |

| | | | |
|---|---|---|---|
| Fig. 2U | Both = 6 mice<br>Auditory only = 6 mice<br>Visual only = 6 mice<br>None = 6 mice | Student's t-test | Both vs. Auditory only: $P$= 0.0155 *<br>Both vs. Visual only: $P$= 0.0003 ***<br>Both vs. None: $P$= 2.3295E-5 *** |
| Fig. 3C | Footshock = 5 mice<br>Auditory = 5 mice<br>Vision = 5 mice | Student's t-test | Footshock vs. Auditory: $P$= 0.2101 n.s.<br>Footshock vs. Vision: $P$= 0.0444 *<br>Auditory vs. Vision: $P$= 0.0149 * |
| Fig. 3F | Footshock = 5 mice<br>Auditory = 5 mice<br>Vision = 5 mice | Student's t-test | Footshock vs. Auditory: $P$= 0.0109 *<br>Footshock vs. Vision: $P$= 0.3406 n.s.<br>Auditory vs. Vision: $P$= 0.0004 *** |
| Fig. 3I | Footshock = 5 mice<br>Auditory = 5 mice<br>Vision = 5 mice | Student's t-test | Footshock vs. Auditory: $P$= 0.1312 n.s.<br>Footshock vs. Vision: $P$= 0.0007 ***<br>Auditory vs. Vision: $P$= 0.0003 *** |
| Fig. 3L | Footshock = 6 mice<br>Auditory = 6 mice<br>Vision = 6 mice | Student's t-test | Footshock vs. Auditory: $P$= 4.6816E-6 ***<br>Footshock vs. Vision: $P$= 1.8774E-6 ***<br>Auditory vs. Vision: $P$= 0.1283 n.s. |
| Fig. 3N | Ctrl = 16 mice<br>TeNT = 16 mice | Student's t-test | Freezing time: Ctrl vs. TeNT: $P$= 6.5645E-6 ***<br>Sniffing time: Ctrl vs. TeNT: $P$= 0.0225 *<br>Time spent in A1: Ctrl vs. TeNT: $P$= 1.8384E-5 *** |
| Fig. 3O | Ctrl = 9 mice<br>TeNT = 9 mice | Student's t-test | Ctrl vs. TeNT: $P$= 0.5139 n.s. |
| Fig. 3Q | Ctrl = 16 mice<br>TeNT = 14 mice | Student's t-test | Freezing time: Ctrl vs. TeNT: $P$= 1.1306E-7 ***<br>Sniffing time: Ctrl vs. TeNT: $P$= 8.5051E-5 ***<br>Time spent in A1: Ctrl vs. TeNT: $P$= 5.7365E-6 *** |
| Fig. 3R | Ctrl = 8 mice<br>TeNT = 8 mice | Student's t-test | Ctrl vs. TeNT: $P$= 0.6834 n.s. |
| Fig. 3T | Ctrl = 9 mice<br>hM4Di = 9 mice | Student's t-test | Freezing time: Ctrl vs. hM4Di: $P$= 0.8152 n.s.<br>Sniffing time: Ctrl vs. hM4Di: $P$= 0.8088 n.s.<br>Time spent in A1: Ctrl vs. hM4Di: $P$= 0.2906 n.s. |
| Fig. 3U | Ctrl = 9 mice<br>hM4Di = 9 mice | Student's t-test | Ctrl vs. hM4Di: $P$= 0.0235 * |
| Fig. 4B | Pre = 9 mice<br>Post = 9 mice | Student's t-test | Pre vs. Post: $P$= 9.0573E-8 *** |
| Fig. 4D | Pre = 9 mice<br>Post = 9 mice | Student's t-test | Pre vs. Post: $P$= 0.3868 n.s. |
| Fig. 4G | Before = 15 cells from 3 mice<br>After = 15 cells from 3 mice | Student's t-test | Before vs. After: $P$= 7.5663E-11 *** |
| Fig. 4H | Ctrl = 9 mice<br>hM4Di = 9 mice | Student's t-test | Freezing time: Ctrl vs. hM4Di: $P$= 6.0807E-5 ***<br>Sniffing time: Ctrl vs. hM4Di: $P$= 3.8316E-5 ***<br>Time spent in A1: Ctrl vs. hM4Di: $P$= 6.3266E-6 *** |
| Fig. 4I | Ctrl = 9 mice<br>hM4Di = 9 mice | Student's t-test | Ctrl vs. hM4Di: $P$= 0.0060 ** |
| Fig. 4K | Ctrl = 9 mice | Student's t-test | Freezing time: Ctrl vs. TeNT: $P$= 0.0003 *** |

| | | | |
|---|---|---|---|
| | TeNT = 9 mice | | Sniffing time: Ctrl vs. TeNT: $P$= 2.2078E-5 ***<br>Time spent in A1: Ctrl vs. TeNT: $P$= 2.4754E-6 *** |
| Fig. 4L | Ctrl = 9 mice<br>TeNT = 9 mice | Student's t-test | Ctrl vs. TeNT: $P$= 0.0021 ** |
| Fig. 5B | EYFP = 10 mice<br>hM4Di = 10 mice | Student's t-test | EYFP vs. hM4Di: $P$= 0.0006 *** |
| Fig. 5C | EYFP = 10 mice<br>hM4Di = 10 mice | Student's t-test | EYFP vs. hM4Di: $P$= 0.0034 ** |
| Fig. 5E | EYFP = 6 mice<br>hM4Di = 6 mice | Student's t-test | EYFP vs. hM4Di: $P$= 0.8424 n.s. |
| Fig. 5F | EYFP = 6 mice<br>hM4Di = 6 mice | Student's t-test | EYFP vs. hM4Di: $P$= 0.3576 n.s. |
| Fig. 5M | Ctrl = 14 cells<br>PTX = 14 cells<br>APV/CNQX = 14 cells | Student's t-test | Ctrl vs. PTX: $P$= 0.6491 n.s.<br>PTX vs. APV/CNQX: $P$= 1.2686E-7 *** |
| Fig. 5O | Mut = 8 mice<br>PACAP1.0 = 8 mice | Student's t-test | Mut vs. PACAP1.0: $P$= 0.0007 *** |
| Fig. 5Q | Glu = 11 cells<br>PACAP1-38 = 11 cells | Student's t-test | Glu vs. PACAP1-38: $P$= 0.0002 *** |
| Fig. 5S | $Adcyap1^{+/+}$ = 10 mice<br>$Adcyap1^{f/f}$ = 10 mice | Student's t-test | $Adcyap1^{+/+}$ vs. $Adcyap1^{f/f}$: $P$= 0.0400 * |
| Fig. 5T | $Adcyap1^{+/+}$ = 10 mice<br>$Adcyap1^{f/f}$ = 10 mice | Student's t-test | $Adcyap1^{+/+}$ vs. $Adcyap1^{f/f}$: $P$= 0.0265 * |
| Fig. 6B | Ctrl = 11 mice<br>CRS = 11 mice | Student's t-test | Ctrl vs. CRS: $P$= 0.4362 n.s. |
| Fig. 6C | Ctrl = 11 mice<br>CRS = 11 mice | Student's t-test | Ctrl vs. CRS: $P$= 0.5492 n.s. |
| Fig. 6D | Ctrl = 11 mice<br>CRS = 11 mice | Student's t-test | Ctrl vs. CRS: $P$= 0.0002 *** |
| Fig. 6E | Ctrl = 11 mice<br>CRS = 11 mice | Student's t-test | Ctrl vs. CRS: $P$= 0.0003 *** |
| Fig. 6G | *Adcyap1* expression: Ctrl = 21 cells; CRS = 26 cells<br>*Adcyap1r1* expression: Ctrl = 33 cells; CRS = 35 cells | Student's t-test | *Adcyap1* expression: Ctrl vs. CRS: $P$= 0.0027 **<br>*Adcyap1r1* expression: Ctrl vs. CRS: $P$= 0.0795 n.s. |
| Fig. 6I | Ctrl = 8 mice<br>CRS = 8 mice | Student's t-test | Peak PACAP $\Delta F / F_0$: Ctrl vs. CRS: $P$= 0.0080 **<br>FWHM: Ctrl vs. CRS: $P$= 0.0230 * |
| Fig. 6K | Ctrl = 9 mice<br>CRS = 10 mice | Student's t-test | Peak GCaMP $\Delta F / F_0$: Ctrl vs. CRS: $P$= 0.0282 *<br>FWHM: Ctrl vs. CRS: $P$= 2.9015E-5 *** |
| Fig. 6M | Ctrl = 9 mice<br>OE = 9 mice | Student's t-test | Ctrl vs. OE: $P$= 0.0643 n.s. |
| Fig. 6N | Ctrl = 9 mice<br>OE = 9 mice | Student's t-test | Ctrl vs. OE: $P$= 0.3179 n.s. |

| | | | |
|---|---|---|---|
| Fig. 6O | Ctrl = 9 mice<br>OE = 9 mice | Student's t-test | Ctrl vs. OE: $P = 0.0015$ ** |
| Fig. 6P | Ctrl = 9 mice<br>OE = 9 mice | Student's t-test | Ctrl vs. OE: $P = 0.0040$ ** |
| Supplementary Fig. 1B | Ctrl = 9 mice<br>TeNT = 9 mice | Student's t-test | Freezing time: Ctrl-Before vs. TeNT-Before: $P = 0.3100$ n.s.<br>Ctrl-During vs. TeNT-During: $P = 4.7972E-5$ ***<br>Sniffing time: Ctrl-Before vs. TeNT-Before: $P = 0.2911$ n.s.<br>Ctrl-During vs. TeNT-During: $P = 0.0002$ ***<br>Time spent in A1: Ctrl-Before vs. TeNT-Before: $P > 0.9999$ n.s.<br>Ctrl-During vs. TeNT-During: $P = 0.0006$ *** |
| Supplementary Fig. 5D | $Adcyap1^{+/+}$ = 3 mice<br>$Adcyap1^{f/f}$ = 3 mice | Student's t-test | ATm: $Adcyap1^{+/+}$ vs. $Adcyap1^{f/f}$: $P = 0.0013$ **<br>DG: $Adcyap1^{+/+}$ vs. $Adcyap1^{f/f}$: $P = 0.6651$ n.s. |
| Supplementary Fig. 6C | Ctrl = 11 mice<br>CRS = 11 mice | Student's t-test | Number of entries: Ctrl vs. CRS: $P = 0.0011$ **<br>Time in central area: Ctrl vs. CRS: $P = 0.0074$ **<br>Distance in central area: Ctrl vs. CRS: $P = 0.0120$ * |
| Supplementary Fig. 6F | Ctrl = 11 mice<br>CRS = 11 mice | Student's t-test | Number of entries: Ctrl vs. CRS: $P = 0.0339$ *<br>Time spent in OA: Ctrl vs. CRS: $P = 0.0067$ **<br>Distance in OA: Ctrl vs. CRS: $P = 0.0212$ * |
| Supplementary Fig. 6I | Ctrl = 9 mice<br>OE = 9 mice | Student's t-test | Ctrl vs. OE: $P = 1.6054E-6$ *** |
