## Supplementary Table 3 Summary of mouse lines and reagents. for "Multisensory integration in thalamoamygdala pathway for fear representation shared between self and others"

| | | |
|---|---|---|
| **Mouse Lines** | | |
| *Adcyap1*-2A-Cre | Jackson Laboratory | Cat # JAX: 030155<br>RRID: IMSR_JAX: 030155 |
| *Cck*-IRES-Cre | Jackson Laboratory | Cat # JAX: 012706<br>RRID: IMSR_JAX: 012706 |
| *Slc17a7*-IRES-Cre | Jackson Laboratory | Cat # JAX: 023527<br>RRID: IMSR_JAX: 023527 |
| $Adcyap1^{\text{f/f}}$ | GemPharmatech | Cat # T023738<br>RRID: N/A |
| **Antibodies** | | |
| Rabbit polyclonal anti-GFP | Abcam | Cat # ab290; RRID: AB_303395 |
| Chicken polyclonal anti-GFP | Abcam | Cat # ab13970; RRID: AB_300798 |
| Rabbit polyclonal anti-mCherry | Abcam | Cat # ab167453; RRID: AB_2571870 |
| Chicken polyclonal anti-mCherry | Abcam | Cat # ab205402; RRID: AB_2722769 |
| Rabbit polyclonal anti-Calbindin | Swant | Cat # CB38a; RRID: AB_3107026 |
| Mouse monoclonal anti-Calretinin | Swant | Cat # 6B3; RRID: AB_10000320 |
| Rabbit monoclonal anti-DDDDKtag | Abcam | Cat # ab205606; RRID: AB_2916341 |
| **Bacterial and virus strains** | | |
| AAV2/9-CMV-DIO-EGFP-2A-TeNT | TaiTool Co., Ltd | N/A |
| AAV2/9-EF1α-DIO-EYFP | BrainVTA Co., Ltd | N/A |
| AAV2/9-hSyn-DIO-hM4Di-mCherry | TaiTool Co., Ltd | N/A |
| AAV2/9-hSyn-DIO-mCherry | TaiTool Co., Ltd | N/A |
| AAV2/9-hSyn-hM4Di-2A-EGFP | TaiTool Co., Ltd | N/A |
| AAV2/9-hSyn-EGFP | TaiTool Co., Ltd | N/A |
| AAV2/9-hSyn-EGFP-2A-TeNT | TaiTool Co., Ltd | N/A |
| AAV2/9-hSyn-DIO-ChR2-mCherry | TaiTool Co., Ltd | N/A |
| AAV2-retro-hSyn-Cre | TaiTool Co., Ltd | N/A |
| AAV2/9-hSyn-DIO-GCaMP7 | TaiTool Co., Ltd | N/A |
| AAV2/9-hSyn-EGFP-2A-Cre | BrainVTA Co., Ltd | N/A |
| AAV2/1-hSyn-Flp | TaiTool Co., Ltd | N/A |
| AAV2/9-hSyn-Con/Fon-EYFP | TaiTool Co., Ltd | N/A |
| AAV2/9-hSyn-Con/Fon-EGFP-2A-TeNT | TaiTool Co., Ltd | N/A |
| AAV2/9-EF1α-DIO-EGFP-2A-TVA | BrainVTA Co., Ltd. | N/A |
| AAV2/9-EF1α-DIO-oRVG | BrainVTA Co., Ltd. | N/A |
| RV-EnvA-ΔG-DsRed | BrainVTA Co., Ltd. | N/A |
| AAV2/9-EF1α-DIO-Adcyap1-3×FLAG | TaiTool Co., Ltd | N/A |
| AAV2/9-hSyn-PACAP1.0 | BrainVTA Co., Ltd. | N/A |
| AAV2/9-hSyn-PACAP1.0mut | BrainVTA Co., Ltd. | N/A |
| AAV2/8-DIO-EGFP-Syb2 | OBiO Technology | N/A |

| | | |
| --- | --- | --- |
| **Chemicals** | | |
| PACAP 1-38 | MedChemExpress | Cat # HY-P0221 |
| TTX | Tocris | Cat # 1078 |
| CNQX | Tocris | Cat # 0190 |
| Picrotoxin | Tocris | Cat # 1128 |
| 4-AP | Sigma | Cat # 275875 |
| APV | Tocris | Cat # 0106 |
| DAPI | Sigma | Cat # D9542 |
| CNO | Enzo Life Science | Cat # BML-NS105 |
| **Critical commercial assays** | | |
| RNAscope Multiplex Fluorescent Detection Kit v2 | Advanced Cell Diagnostics | Cat # SJ.ACD.323110 |
| RNAscope Probe - Mm-Adcyap1-C1 | Advanced Cell Diagnostics | Cat # SJ.ACD.405911 |
| RNAscope Probe- Mm-Cck-C3 | Advanced Cell Diagnostics | Cat # SJ.ACD.402271-C3 |
| RNAscope Probe- Mm-Fos-C2 | Advanced Cell Diagnostics | Cat # SJ.ACD.316921-C2 |
| RNAscope Probe- Mm-Slc17a6-C2 | Advanced Cell Diagnostics | Cat # SJ.ACD.319171-C2 |
| RNAscope Probe- Mm-Slc32a1-C3 | Advanced Cell Diagnostics | Cat # SJ.ACD.319191-C3 |
| Opal 520 | Akoya Biosciences | Cat # FP1487001KT |
| Opal 570 | Akoya Biosciences | Cat # FP1488001KT |
| Opal 690 | Akoya Biosciences | Cat # FP1497001KT |
| RNAscope Probe Diluent | Advanced Cell Diagnostics | Cat # 300041 |
| RNAscope Target Retrieval Reagent | Advanced Cell Diagnostics | Cat # 322000 |
| RNAscope wash buffer | Advanced Cell Diagnostics | Cat # 310091 |
| AceQ Universal U+ Probe Master Mix V2 | Vazyme Biotech Co., Ltd | Cat# Q513-02 |
| Single Cell-to-CT™ qRT-PCR Kit | Thermo Fisher Scientific | Cat # 4458237 |
| Single Cell Sequence Specific Amplification Kit | Vazyme Biotech Co., Ltd | Cat # P621-01 |
| PrimeTime™ qPCR assay *Adcyap1* | Integrated DNA Technologies | Cat # Mm.PT.58.31241204 |

| | | |
| --- | --- | --- |
| PrimeTime™ qPCR assay *Adcyap1r1* | Integrated DNA Technologies | Cat # Mm.PT.58.32800544 |
| PrimeTime™ qPCR assay *Gapdh* | Integrated DNA Technologies | Cat # Mm.PT.39a.1 |
| Primers for *Adcyap1* qPCR:<br>TCACAGATAGCTACAGCCGC<br>TACCTTTTCCCTAGCACGGC | This paper | N/A |
| Primers for *Actb* qPCR:<br>CATTGCTGACAGGATGCAGAAGG<br>TGCTGGAAGGTGGACAGTGAGG | This paper | N/A |
| **Software and Algorithms** | | |
| ImageJ | NIH | https://imagej.net/ij/ |
| pClamp 10 | Molecular Devices (Axon Instruments) | https://www.moleculardevices.com/ |
| MATLAB | MathWorks | https://www.mathworks.com |
| Spike2 | Cambridge Electronic Design (CED) | https://ced.co.uk/products/spkovin |
| Inscopix Data Processing Software | Inscopix | https://iq.inscopix.com/support-products/data-processing-software |
| EthoVision XT 14 | Noldus Information Technology | https://www.noldus.com/ethovision |
| Audacity | Audacity Team | https://www.audacityteam.org/ |
